# Ryanodine receptor leak impairs subicular neuronal excitability and signal integration in a Fragile X mouse model

**DOI:** 10.64898/2026.12.08.772366

**Authors:** Pan-Yue Deng, Vitaly A. Klyachko

## Abstract

Fragile X syndrome (FXS), the most common inherited form of intellectual disability and autism, is caused by silencing of the *FMR1* gene and loss of fragile X messenger ribonucleoprotein (FMRP). Subiculum plays a critical role in integrating and relaying information from hippocampus to cortex. Here, we show that FMRP controls intrinsic excitability of subicular neurons in a rapid, translation-independent manner. Furthermore, FMRP regulates excitatory potential summation and coincidence detection through a signaling pathway consisting of T-type Ca^2+^ (Ca_T_) channels, ryanodine receptors (RyRs) and small conductance Ca^2+^-activated K^+^ (SK) channels. Loss of FMRP causes RyR leak, which exaggerates RyR-mediated Ca^2+^-induced Ca^2+^ release (CICR) in response to Ca_T_ channel activation. This abnormal amplification of Ca^2+^ signals drives excessive SK channel activation, ultimately impairing intrinsic excitability, input summation and coincidence detection of subicular neurons. Critically, RyR stabilization with S107 fully rescues all of these functional defects. Our study reveals a mechanism underlying FMRP regulation of excitability and information processing through RyR-mediated CICR, and identifies RyRs as a potential target to correct dysregulated excitability and impaired information processing in FXS.

## Introduction

Fragile X syndrome (FXS) is the most common inherited form of intellectual disability and leading monogenic cause of autism spectrum disorders. The disorder is caused by transcriptional silencing of the *FMR1* gene and loss of fragile X messenger ribonucleoprotein (FMRP)^1^. FMRP regulates expression and function of numerous ion channels, and its absence results in widespread defects in neuronal excitability, neurotransmission and information processing^2,3^. Studies of channelopathies in FXS have been primarily focused on ion channels in the plasma membrane, including a number of K^+^, Ca^2+^, Na^+^ and HCN channels^2–5^. Signaling through many plasma-membrane channels is amplified and modulated by intracellular cascades, such as ryanodine receptors (RyRs) located on the endoplasmic reticulum (ER)^6^. By shaping Ca^2+^ signals from the plasma membrane, RyRs play an essential role in regulating neuronal excitability, neurotransmission, synaptic plasticity, and information processing^6,7^.

RyRs are Ca^2+^ release channels and key regulators of neuronal intracellular Ca^2+^ dynamics, controlling Ca^2+^ release from the ER to shape excitability and synaptic signaling^6,8^. Through close apposition with Ca^2+^-conducting channels in the plasma membrane, RyRs assemble into localized Ca^2+^ signaling domains. Within these domains, RyRs sense local Ca^2+^ influx and trigger Ca^2+^-induced Ca^2+^ release (CICR), amplifying cytosolic Ca^2+^ transients to modulate nearby Ca^2+^-activated ion channels^9^. Diverse intracellular factors regulate RyR gating, including ions (Ca^2+^ as the primary agonist and Mg^2+^ as an endogenous antagonist), protein kinases and phosphatases, and, in particular, regulatory proteins such as calmodulin and calstabins^10,11^. Calstabins (FKBP12 and FKBP12.6) are essential for coupled gating between RyRs^7^, which synchronizes the opening of neighboring RyR channels to promptly amplify local Ca^2+^ signals. Importantly, calstabins stabilize the closed state of the RyR channel, thereby preventing aberrant Ca^2+^ leak^11^. RyR-mediated Ca^2+^ signaling is fundamental to hippocampal function, driving the formation and consolidation of spatial memory as well as activity-induced gene expression in hippocampal neurons^10^. Indeed, increasing evidence suggests that dysregulation of RyR-associated Ca^2+^ dynamics contributes to neurodegenerative disorders, including Alzheimer’s, Parkinson’s, and Huntington’s diseases^12,13^. However, whether and how the RyR-mediated CICR is altered in FXS remains largely unknown.

Subiculum is the primary output region of the hippocampus and plays a critical role in integrating and relaying information to entorhinal cortex and other brain areas^14,15^. Subicular principal neurons exhibit distinct firing properties (ie, burst-firing and regular-firing), enabling them to transform synaptic inputs into distinct patterns of action potential (AP) output^14,15^. Specifically, bursting cells integrate synaptic inputs to generate burst firing that enhances the encoding and relay of hippocampal information to downstream brain regions. These features establish bursting cells as a key computational hub for integrating, transforming, and routing hippocampal memory representations to the cortex for long-term storage^16–18^, underscoring the importance of bursting cells as a critical hub for integrating and relaying hippocampal output to downstream cortical regions^19^. The integration of convergent synaptic inputs is governed by multiple factors^20–22^, particularly the intrinsic properties of plasma-membrane ion channels and their interplay with intracellular Ca^2+^ signals which regulate activity-dependent synaptic dynamics^23,24^. Although hippocampal defects have been extensively studied in FXS, whether integration of hippocampal output within the subiculum is affected in this disorder has yet to be investigated. We therefore probe whether and how FMRP interacts with RyR-mediated CICR to regulate neuronal excitability and signal integration in the subiculum.

## Results

### FMRP regulates subicular neuron excitability independently of translation

While hippocampal circuit dysfunction in FXS is well documented, whether loss of FMRP affects its primary output structure, the subiculum, remains largely unexplored. Accordingly, we first examined excitability of subicular neurons in wildtype (WT) and *Fmr1* knockout (KO) mice. The subicular bursting cells are critical for the consolidation of hippocampal short-term memories into permanent cortical storage^16–18^. We thus focused on bursting cells (Fig. 1a, b), and found that these cells exhibited reduced excitability in KO mice, as evidenced by a lower number of APs fired in response to ramp depolarization (Fig. 1c; the statistical data for all measurements in this study are listed in Supplementary Table 1). We further observed a significant increase in current threshold (rheobase, Fig. 1e) and the corresponding charge transfer (Fig. 1f), while AP voltage threshold was unaffected (Fig. 1d). Changes in rheobase but not in voltage threshold suggest alterations in the membrane input resistance at subthreshold depolarizing potentials, which we indeed observed in the subicular KO neurons (Fig. 1g). Notably, all other AP metrics and passive membrane properties were unaffected in the KO mice, including the initial inter-AP interval, number of APs per burst, maximal AP rise rate, rise time, fall time, duration, and amplitude (Supplementary Fig. 1b–h), as well as the resting membrane potential and cell capacitance (Supplementary Fig. 1i, j), indicating that both voltage-gated K^+^ and Na^+^ channels are largely unaffected in subicular KO neurons. Furthermore, the dysregulated excitability appears to be cell-autonomous, as these defects persisted in cells isolated from circuit activity by pharmacological inhibition of glutamatergic and GABAergic receptors (μM: 10 DNQX, 50 APV, 10 MPEP, 5 gabazine, and 2 CGP55845) (Supplementary Fig.1k–z).

**Fig. 1.**
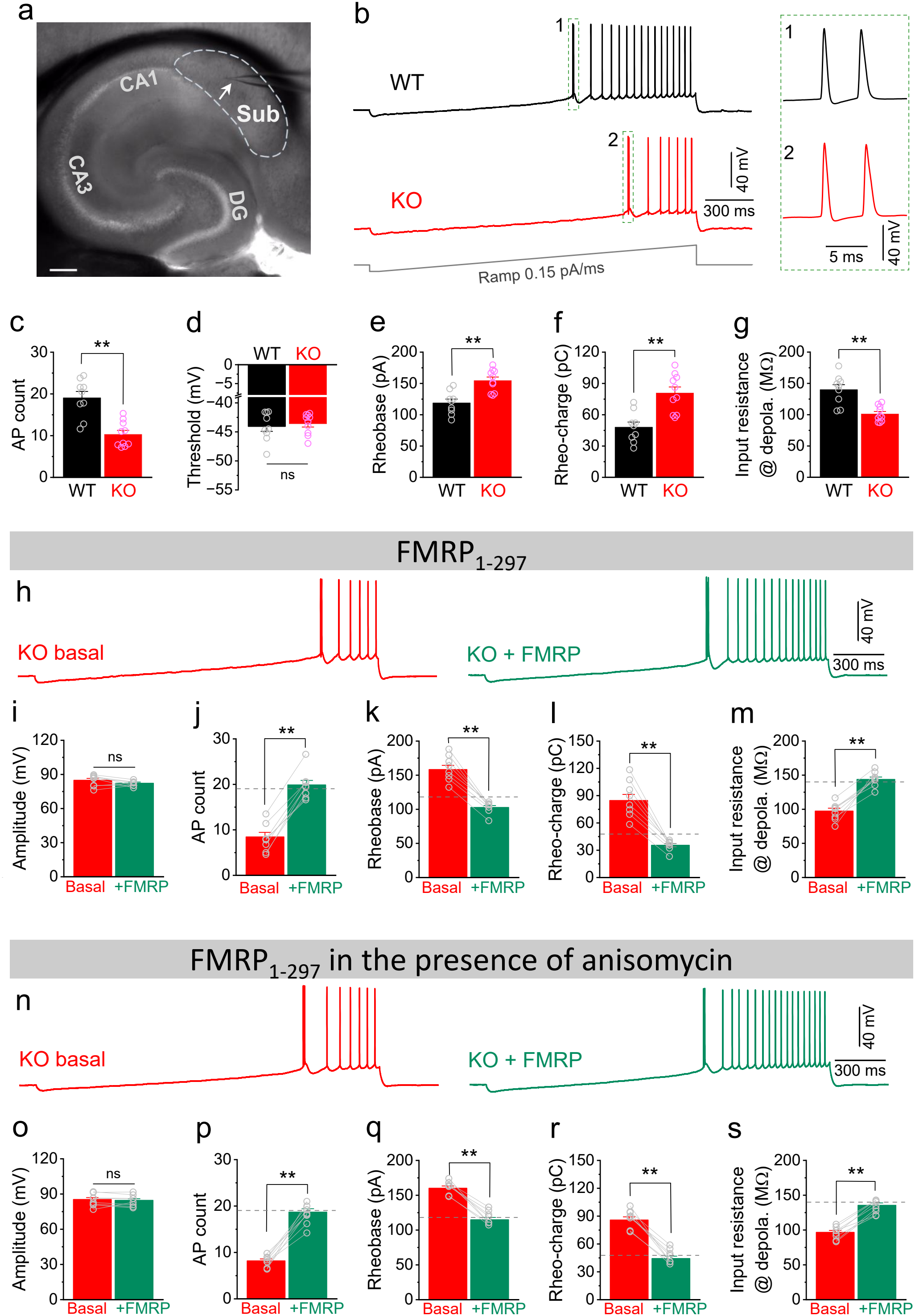
FMRP regulates subicular neuron excitability independently of translation. **a.** DIC image of a horizontal hippocampus slice showing the location of subiculum (Sub), delimited by the dashed line. Arrow points to the recording pipette. DG: dentate gyrus. Scale bar 200 μm. **b.** Identification of subicular bursting cells. APs were evoked by a ramp current injection via recording pipette (0.15 pA/ms, lower trace) in WT (black) or *Fmr1* KO (red) subicular cells. Representative AP traces showing an initial burst of 2 APs (enlarged in right panel) and followed by a train of single APs. **c**–**g.** Analyses of core excitability parameters in subicular cells from WT and *Fmr1* KO mice using ramp current injection protocol shown in (b). **c.** Number of APs evoked by ramp current injection. **d.** AP voltage threshold. **e**, **f.** AP rheobase (**e**) and rheobase charger transfer (**f**). **g.** Membrane input resistance at subthreshold depolarizing potentials. **h.** Representative AP traces recorded before and 20 min after FMRP_1-297_ dialysis. **i.** AP amplitude before and 20-min FMRP_1-297_ dialysis. **j**–**m.** FMRP_1-297_ restored the number of APs (**j**), rheobase (**k**, **l**), and input resistance (**m**) in KO neurons to WT levels, as indicated by the dashed lines (basal WT mean values from Fig. 1c, 1e–g). **n**–**s.** Same as (**h**–**m**), but in the presence of anisomycin. Note that, in the presence of anisomycin, FMPR_1-297_ was still able to normalize all excitability metrics in *Fmr1* KO neurons. For all figures, *, *p* < 0.05; **, *p* < 0.01; ns, not significant. Circles in bar graphs represent individual data points; Line-connected circle pair denotes measurements from the same cell before and 20 min after FMRP_1-297_. The statistical data for all figures are listed in Supplementary Table 1.

To probe the mechanism by which FMRP modulates subicular neuron excitability, we re-introduced the N-terminal FMRP fragment (FMRP_1-297_), which lacks the KH2 and RGG RNA-binding domains and thus cannot bind polyribosomes or directly regulate translation^25–27^. FMRP_1-297_ (100 nM) was applied intracellularly via the recording pipette into subicular KO neurons, as we described previously^25–27^. In these experiments, only recordings without significant AP amplitude rundown within 20 min of intracellular FMRP_1-297_ dialysis were included in the analysis (Fig. 1i, o; Supplementary Fig. 2b). We found that FMRP_1-297_ effectively restored subicular neuron excitability in the KO mice, as evidenced by the number of APs (Fig. 1h, j), rheobase (Fig. 1k, l), and input resistance (Fig. 1m). Moreover, this effect occurred independently of protein translation, as it was still able to rescued excitability defects in the presence of anisomycin (20 μM, pretreated with >2 hrs and continuously included in the recording pipettes (Fig. 1n–s). In comparison, heat-inactivated FMRP_1-297_ failed to restore excitability of KO neurons (Supplementary Fig. 2a–f). Together, these findings demonstrate that FMRP regulates the intrinsic excitability of subicular neurons via a rapid, translation-independent mechanism, likely by modulating membrane input resistance.

### Ca_T_ and SK channels mediate FMRP regulation of subicular neuron excitability

The characteristic burst-firing phenotypes of these subicular cells depend on activation of T-type voltage-gated Ca^2+^ (Ca_T_) channels^28^. We thus asked whether the Ca_T_ channels are involved in the dysregulated excitability of subicular neurons from the KO mice. Inhibition of Ca_T_ channels with Z944 (2 μM) enabled all identified bursting cells to fire a regular-spiking train (Fig. 2a), confirming that Ca_T_ channels play a critical role in their burst firing properties. More importantly, inhibition of Ca_T_ channels eliminated all genotypic differences in excitability, including the number of APs (Fig. 2b, upper panel), rheobase (Fig. 2c, d, upper panels), and input resistance (Fig. 2e, upper panel). Notably, the Z944-induced relative changes in these excitability metrics were more pronounced in the KO mice (Fig. 2b–e, lower panels). While, at first glance, these findings appear to indicate an increase in Ca_T_ channel function in the KO mice, an enhancement of Ca_T_ function alone would be expected to increase, rather than decrease, excitability in the absence of FMRP. Thus, downstream effectors that exert opposite effects on excitability are likely involved. Because Ca_T_ channel activation raises local Ca^2+^ levels, the obvious downstream candidates are Ca^2+^-activated K⁺ channels, specifically the large conductance voltage- and Ca^2+^-activated K^+^ channels (BK) and/or small conductance Ca^2+^-activated K^+^ channels (SK).

**Fig. 2.**
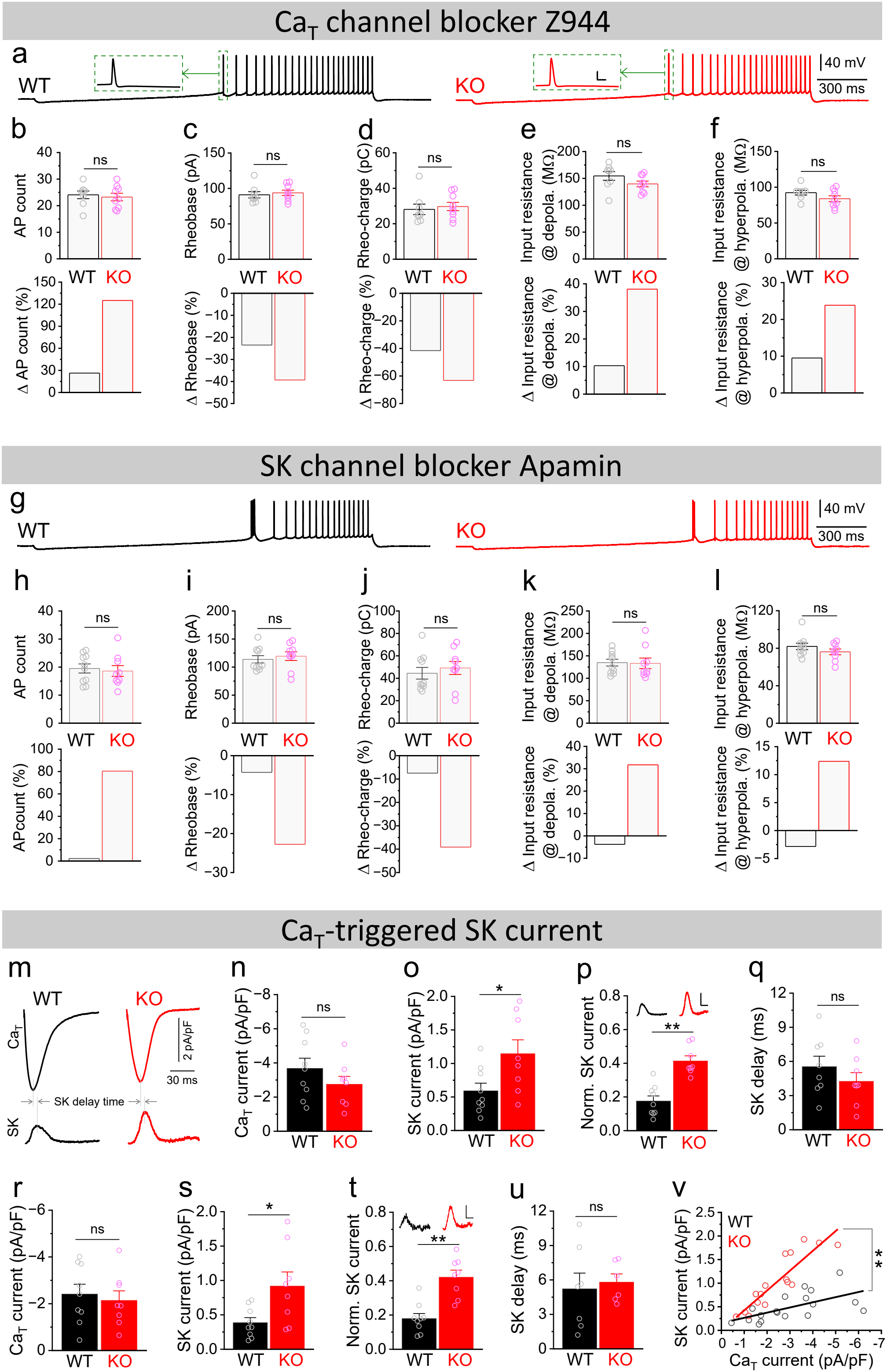
Ca_T_ and SK channels mediate FMRP regulation of subicular neuron excitability. **a.** Sample AP traces in the presence of Ca_T_ blocker Z944; inserts show that Z944 eliminated the initial burst firing properties (scale bars for inserts: 2 ms, 30 mV). **b**–**f.** Ca_T_ channel blocker Z944 eliminated genotypic differences in excitability parameters. Upper panels are absolute values: number of APs (**b**), rheobase (**c**, **d**), and input resistance at depolarizing (**e**) and hyperpolarizing (**f**) potentials. Lower panels are percentage changes relative to values in the absence of Z944, showing larger effects of Z944 on KO neurons. Note that there are no error bars in percentage changes, because values are normalized differences between group means with and without Z944 (**b**–**f** relative to Fig. 1c, e–**g** and **supplementary** Fig. 1a, respectively). **g**–**l.** Same as (**a**–**f**), but for SK channel blocker apamin. **m.** Sample traces of Ca_T_ current and the resulting SK current. Ca_T_ current was evoked by depolarizing cell to −40 mV, with (**m**–**q**) or without (**r**–**u**) a hyperpolarization prepulse. Dashed lines denote the peak time points of both currents, defining the SK delay time. **n**–**q.** Amplitudes of Ca_T_ currents (**n**) and SK current (**o**, absolute values; **p**, values normalized to Ca_T_ current). Delay of SK currents (**q**). Scale bars in insert (**p**), 20 ms and 20% of normalized current. **r**–**u.** Same as (**n**–**q**), but for smaller Ca_T_ currents. **v.** SK currents were plotted against corresponding Ca_T_ currents and linearly fitted. *, *p* < 0.05; **, *p* <0.01; ns, not significant.

Given the established role of BK channels in regulating AP duration^29^, our observation that AP duration was unaffected in subicular neurons (Supplementary Fig. 1g, w) argues against BK contribution in these defects. We therefore examined whether SK channels play a role, and found that inhibition of SK channels with apamin (300 nM) eliminated all differences in excitability metrics between genotypes (Fig. 2h–k, upper panels). Similar to the effects of the Ca_T_ channel blocker, apamin induced larger relative changes in all of these parameters in the KO mice (Fig. 2h–k, lower panels), suggesting an increase in SK channel activity. Given that SK currents intrinsically act to reduce excitability, these findings support the hypothesis that SK channels function as downstream effectors of Ca_T_ channels in this phenomenon. If this is the case, a prior inhibition of SK channels should prevent the Ca_T_ channel blocker Z944 from exerting different effects on excitability between genotypes. Indeed, in the presence of apamin, Z944 had comparable effects in both genotypes on all major excitability metrics, including the number of APs (Supplementary Fig. 3a, b), rheobase (Supplementary Fig. 3c, d), and input resistance (Supplementary Fig. 3e). These findings indicate that both Ca_T_ and SK channels contribute to dysregulated excitability in subicular neurons, and suggest a model in which Ca^2+^ influx through Ca_T_ channels serves as the initial Ca^2+^ source while SK channels act as final effectors to regulate input resistance.

Three possibilities could account for our observations: (1) enhanced intrinsic Ca_T_ channel function, (2) abnormal amplification of Ca^2+^ signals from Ca_T_ to SK channels, or (3) enhanced intrinsic SK channel function, or a combination of these mechanisms. To directly examine these possibilities, we measured both the T-type Ca^2+^ current (Ca_T_ current) and the resulting SK current. Ca_T_ current was elicited by depolarizing cells to −40 mV preceded by a prepulse of −90 mV for 1000 ms, the resulting SK current was isolated by apamin (300 nM) and then Ca_T_ current was isolated by Z944 (2 μM), sequentially. We found that Ca_T_ current was slightly smaller in KO mice but not significantly different between genotypes (Fig. 2m, n), while the SK current was markedly increased in KO mice (Fig. 2m, o). For better comparison, we normalized SK currents to the corresponding Ca_T_ currents, which confirmed the enhanced SK current in KO mice (Fig. 2p). The delay of SK current was unaffected in KO mice (Fig. 2q), indicating that the spatial association of SK channels and their Ca^2+^ sources is likely preserved. We note that lack of differences in Ca_T_ current between genotypes is consistent with our observation above showing that Ca_T_ channel blocker Z944 had comparable effects in both genotypes when SK channels were inhibited with apamin (Supplementary Fig. 3a–e), supporting the notion that Ca_T_ channels *per se* are unaffected in subicular cells of KO mice.

In the preceding experiments, we evoked relatively large Ca_T_ currents, raising the possibility that the resulting high local Ca^2+^ level may saturate SK channels in WT neurons but not in KO neurons if SK channel expression is increased in KO mice. To rule out this possibility, we elicited a smaller Ca_T_ current (Fig. 2r). Under these conditions, we still observed an abnormally increased SK current in KO mice (Fig. 2s, t), without changes in SK current delay (Fig. 2u). The high similarity of normalized SK current within genotypes between the two conditions (Fig. 2p, t) suggests that local Ca^2+^ levels are not sufficient to saturate SK channels in either genotype. For clarity, we plotted SK currents against corresponding Ca_T_ currents, revealing a pronounced enhancement of SK activation in KO mice, as evidenced by the nearly four-fold steeper linear regression slope compared with WT (Fig. 2v).

These findings support a mechanism in which excessive SK channel activation reduces input resistance at depolarizing potentials, thereby decreasing the excitability of subicular neurons in *Fmr1* KO mice. If this is the case, a decrease in input resistance should also be observed at hyperpolarizing potentials, since Ca_T_ channels are a low-voltage-activated conductance that can be activated below the resting membrane potential^30^, thereby leading to increased activation of SK channels. Indeed, we observed a reduction in input resistance in hyperpolarizing state (Supplementary Fig. 1a, q). Moreover, either Ca_T_ channel blocker Z944 (Fig. 2f, upper panel) or SK channel blocker apamin (Fig. 2l, upper panel) eliminated this difference in input resistance, and both inhibitors had a more pronounced effect in the KO mice (Fig. 2f, l, lower panels), further supporting our hypothesis. Consequently, two critical questions arise: what bridges Ca_T_ and SK channel activation, and how?

### Exaggerated CICR drives excessive SK channel activation in subicular neurons of *Fmr1* KO mice

Given that Ca^2+^ influx through Ca_T_ channels itself is unaffected by FMRP loss, while SK currents are markedly increased, we examined whether and to what extent Ca^2+^ signals amplification downstream from Ca_T_ channels contributes to excitability defect in subicular neurons. CICR is a crucial mechanism that amplifies voltage-gated Ca^2+^ channel signals by triggering Ca^2+^ release from internal Ca^2+^ stores^10^. Thapsigargin inhibits sarco/endoplasmic reticulum Ca^2+^-ATPase (SERCA pump), thereby depleting intracellular Ca^2+^ stores^31^. We included thapsigargin (2.5 μM) in the recording pipettes and found that it markedly increased the number of APs (Fig. 3a, b) in both genotypes, indicating that intracellular Ca^2+^ stores play a critical role in controlling subicular neuron excitability. Most importantly, thapsigargin eliminated genotypic differences in key excitability metrics (Fig. 3b–e), supporting a model in which Ca^2+^ influx through Ca_T_ channels is amplified by abnormally enhanced CICR, resulting in excessive activation of SK channels and ultimately decreasing excitability in subicular KO neurons.

**Fig. 3.**
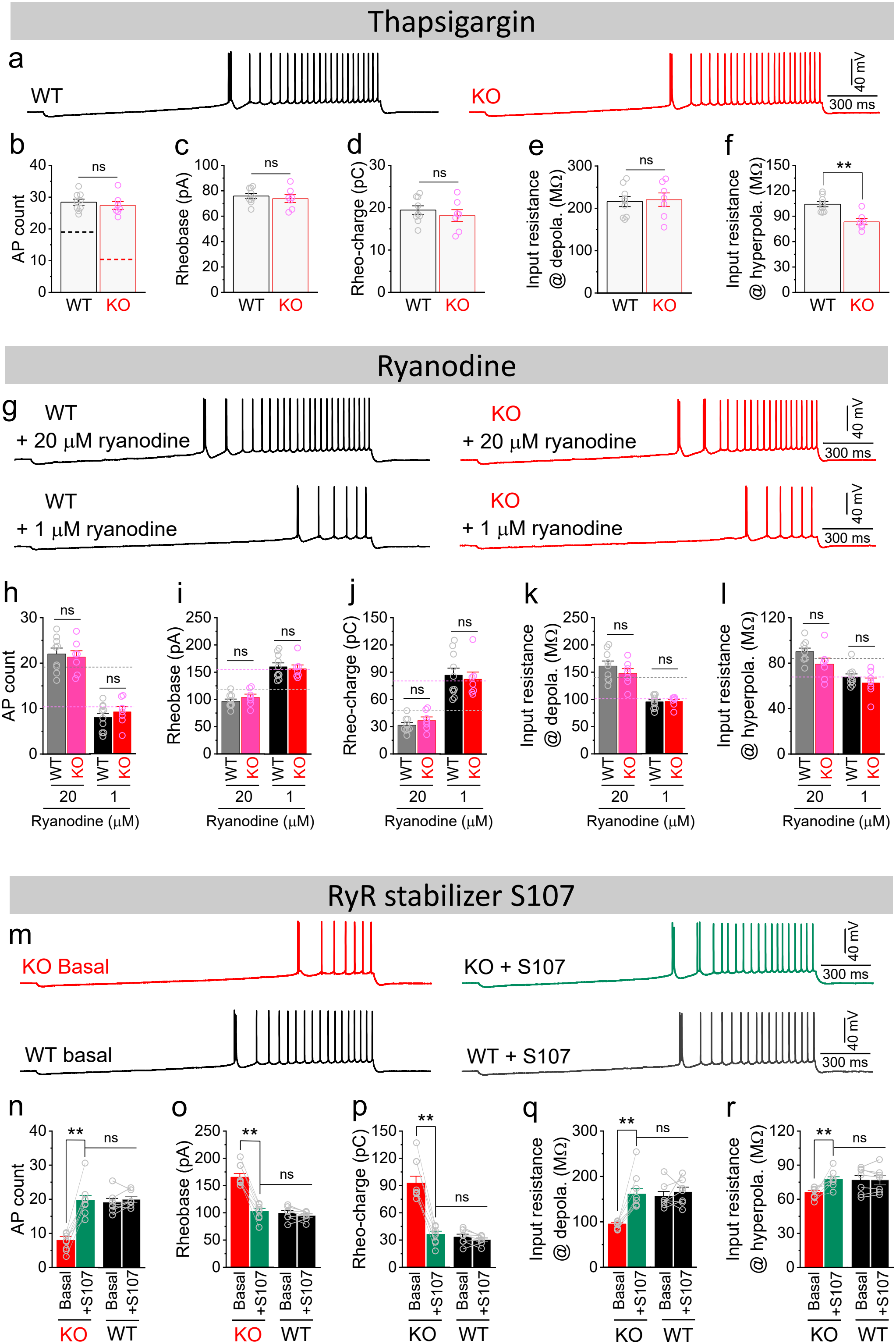
Leaky RyRs drive exaggerated CICR in subicular neurons of *Fmr1* KO mice. **a**–**f.** Thapsigargin eliminated genotypic differences in excitability of subicular neurons: Sample traces (**a**), number of APs (**b**), rheobase (**c**, **d**), and input resistance at depolarizing (**e**) and hyperpolarizing potentials (**f**). For reference, dashed lines in (**b**) denote the basal group mean values (from Fig. 1c), showing that thapsigargin marked increased AP count in both genotypes. **g**–**l.** Sample traces (**g**) and excitability metrics (**h-l**) in WT and KO neurons in the presence of high-(20 μM, *upper panel*) or low-(1 μM, *lower panel*) concentrations of ryanodine, including the number of APs (**h**), rheobase (**i**), rheobase charge transfer (**j**), and input resistance at depolarizing (**k**) and hyperpolarizing (**l**) potentials. For reference, dashed lines in (**h**–**l**) denote basal mean values (gray dashes for WT; magenta dashes for KO; data from Fig. 1c, 1e–g and Supplementary Fig. 1a). Note that low-concentration of ryanodine enables WT neurons to recapitulate KO phenotypes (magenta dashes). **m**–**r.** RyR stabilizer S107 rescues excitability defects in *Fmr1* KO subicular neurons. Representative AP traces recorded before (Basal) and 20 min (+S107) after S107 dialysis (**m**). S107 restored the number of APs (**n**), rheobase (**o**, **p**), and input resistance (**q**, **r**) in KO mice to levels of WT mice. Note S107 had limited effect on subicular neurons from WT mice. **, *p* <0.01; ns, not significant. Line-connected circle pair denotes measurements from the same cell before and 20 min after S107.

We sought to further test this model by examining how manipulations of CICR affect excitability of subicular neurons. First, we included a high concentration of ryanodine (20 μM) in the recording pipette to inhibit RyR-mediated CICR, and found that it eliminated all genotypic differences in excitability metrics (Fig. 3g–h), confirming that the internal Ca^2+^ stores are the core cause of subicular excitability defects. Second, if our model is correct, enhancing CICR in WT neurons should mimic the excitability phenotype of *Fmr1* KO neurons. We tested this hypothesis by taking advantage of the fact that ryanodine has dual effects on the RyR channel activity, such that at low concentrations (<10 μM) it serves as an agonist by promoting a partially open state of RyRs, elevating local Ca^2+^ levels^32^. Consistent with our prediction, including a low concentration of ryanodine (1 μM) in the recording pipettes markedly decreased the number of APs (Fig. 3g, h), elevated rheobase (Fig. 3i, j), and reduced input resistance (Fig. 3k, l) in subicular neurons of WT mice, whereas it had negligible effects on KO mice (Fig. 3g–l). Most importantly, application of low-concentration ryanodine to enhance CICR, shifted all of these excitability metrics in WT neurons to become indistinguishable from *Fmr1* KO neurons (Fig. 3h–l).

Taken together, these results support the hypothesis that the ‘Ca_T_–RyR–SK’ signaling pathway plays a key role in regulating subicular neuron excitability, and exaggerated CICR abnormally amplifies intracellular Ca^2+^ signals, leading to excessive activation of SK channels, reducing input resistance, and ultimately decreasing excitability of subicular neurons in KO mice.

### Leaky RyRs cause exaggerated CICR in subicular neurons of *Fmr1* KO mice

Physiologically, RyRs are fine-tuned to ensure precise control of CICR^11^. Among the factors that regulate RyR gating, FKBP12/12.6 plays a critical role by stabilizing the closed state of the channel and preventing Ca^2+^ leak^7^. Under pathological conditions, such as Alzheimer’s disease, FKBP dissociates from RyRs, destabilizing the channel, increasing Ca^2+^ leak, and ultimately exaggerated CICR^33^. Given that low-concentration of ryanodine which shifts RyRs into a partially open state, enables WT neurons to recapitulate the excitability phenotype of KO neurons (Fig. 2g–l), we hypothesized that RyRs in subicular neurons of KO mice may exist in a similar leaky state. S107 is a RyR stabilizer that enhances the binding of FKBP to RyRs^34^, thereby stabilizing the closed state of the channel, suppressing pathological Ca^2+^ leak without impairing normal stimulus-evoked Ca^2+^ release^35^. If dysregulated excitability in KO neurons results from leaky RyRs, S107 is expected to restore normal RyR gating and rescue the excitability phenotype. To test this possibility, we introduced S107 (10 μM) into subicular cells from KO mice via the recording pipettes using a microperfusion system^25^, and compared the excitability metrics before and 20 min after S107 dialysis within the same cells. In line with our prediction, S107 fully restored excitability of the KO neurons to the WT levels in all metrics (Fig. 3m–r). In comparison, S107 had no significant effect in WT cells (Fig. 3m–r), as would be expected given the absence of RyR leak in normal conditions. Collectively, these results indicate that leaky RyRs drive excessive CICR and thus over-amplify intracellular Ca^2+^ signals in subicular neurons of KO mice.

We next investigated the functional proximity of RyRs, Ca_T_, and SK channels underlying this signaling pathway in subicular neurons. Experimentally, Ca^2+^-signaling distances can be probed using Ca^2+^ chelators BAPTA and EGTA, by taking advantage of their distinct buffering properties^36^. BAPTA exhibits rapid Ca^2+^ chelation and is able to disrupt SK channel activation by Ca^2+^ within several nanometers (nanodomain), while EGTA is a slower Ca^2+^ chelator that can only decouple SK channels from Ca^2+^ sources beyond hundreds of nanometers range (microdomain). We found that inclusion of BAPTA (10 mM) in the recording pipettes eliminated all genotypic differences in excitability metrics (Supplementary Fig. 4a–f), while EGTA did not (Supplementary Fig. 4g–k). Notably, although EGTA did not fully eliminate the genotypic differences in excitability, it nevertheless did markedly alter neuronal excitability, as evidenced by the changes in AP count in both genotypes (Supplementary Fig. 4n). Moreover, EGTA abolished the genotypic difference in input resistance at hyperpolarizing potentials (Supplementary Fig. 4l). To further clarify the spatial association of SK channels and their Ca^2+^ sources, we estimated the relative contributions of ‘nanoscale’ and ‘microscale’ signaling to excitability, through comparison of the changes in AP count by BAPTA and EGTA (Supplementary Fig. 3m–o). This analysis suggests a broad nano-to-microscale coupling of Ca_T_–RyR–SK triad that mediates this signaling pathway (Supplementary Fig. 3p).

### RyR stabilization restores essential signal processing functions of subicular *Fmr1* KO neurons

Excitatory postsynaptic potential (EPSP) summation and coincidence detection are fundamental mechanisms underlying neuronal information processing^22,37,38^. Our results above demonstrate that leaky RyRs exaggerate CICR, ultimately resulting in reduced input resistance in *Fmr1* KO subicular neurons. Given that a reduction in input resistance shortens the membrane time constant, thereby accelerating EPSP decay and limiting temporal summation^39–41^, we hypothesized that these alterations impair EPSP summation and consequently disturb coincidence detection in KO mice.

To test this hypothesis, we first examined excitatory potential summation. Two identical EPSC-like currents were injected through the recording pipette at varying inter-EPSC intervals (Δt from 0 to ±16 ms) and the summated excitatory potentials were measured (Fig. 4a). For better comparison across cells, the current intensity was adjusted to produce an excitatory potential of ∼10 mV when the two inputs were coincident (Δt = 0 ms) and was then held constant for all subsequent measurements for the same cell. We quantified 3 key parameters that are known to correlate with the precision of coincidence detection, namely summation ratio, peak width and decay time of the excitatory potential^27,42^. In line with a decrease in input resistance, the decay of the excitatory potential was significantly faster in cells from KO mice across all intervals (Fig. 4b, lower panel). The peak width was also markedly reduced in KO mice at all inter-EPSC intervals shorter than ±8 ms in KO mice (Fig. 4b, middle panel). Interestingly, the summation ratio was reduced only at inter-EPSC intervals of ±8 ms and beyond, whereas no significant difference was observed within ±4 ms (Fig. 4b, upper panel). This temporal profile is consistent with the ∼5-ms delay in SK channel activation (Fig. 2q, u). In this context, when the two inputs are separated by shorter than ±4 ms, the SK channel-mediated reduction in input resistance is expected to contribute minimally to decreasing EPSP peak summation, given the latency of SK channel activation. Nevertheless, despite the preserved summation ratio within ±4 ms, the shortened peak width and accelerated decay indicate that temporal summation of excitatory potentials is attenuated in KO mice.

**Fig. 4.**
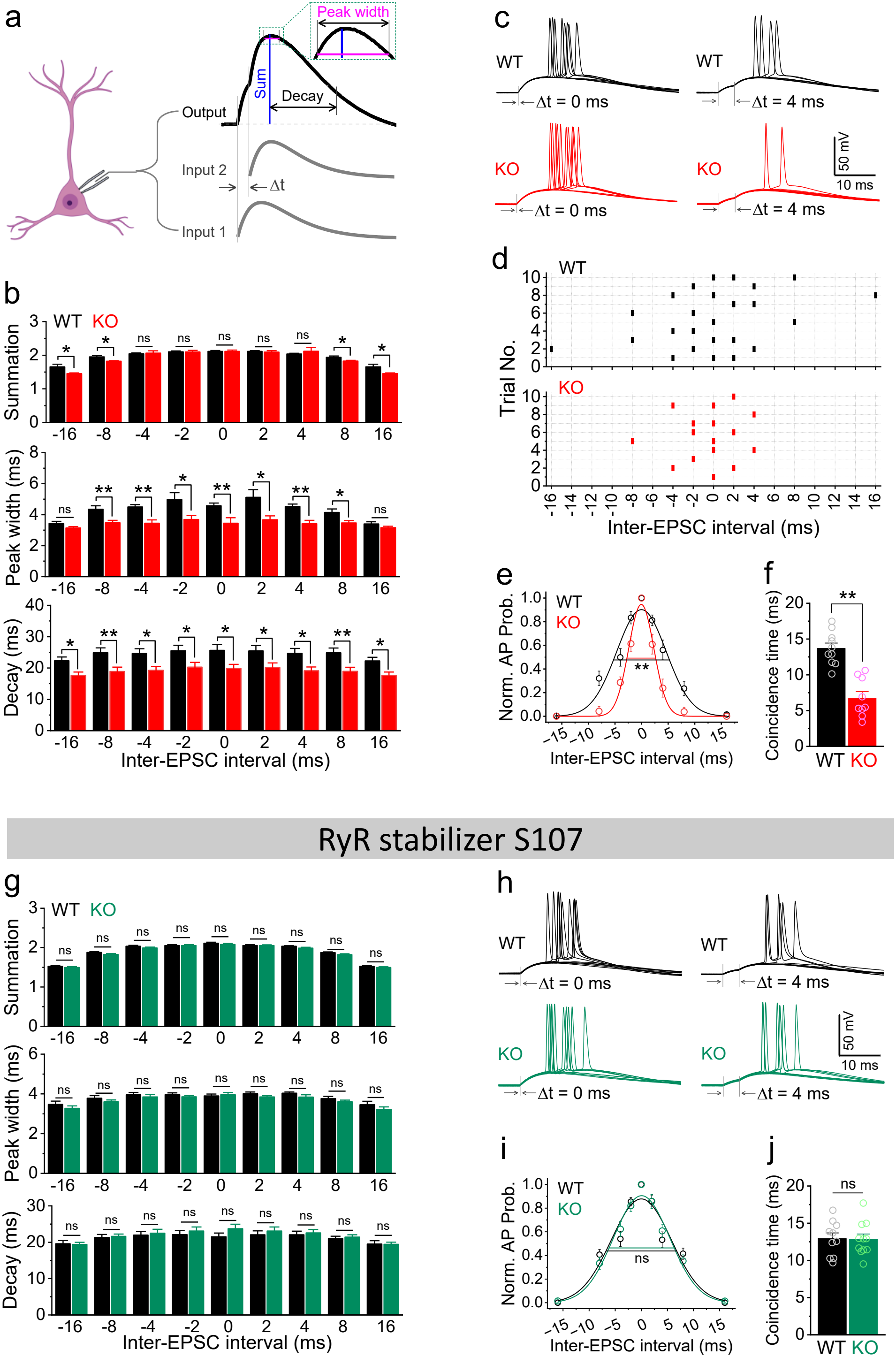
RyR stabilization restores temporal summation and coincidence detection in *Fmr1* KO mice. **a.** Experimental protocol for assessing excitatory potential summation. Two identical EPSC-like currents (*Input 1* and *Input 2*) were injected via recording pipette at varying intervals (Δt = −16 to +16 ms). The resulting changes in membrane potential (*Output*) were recorded. The amplitude of temporal summation was indicated by the vertical blue line (*Sum*). Peak width was the time interval between membrane potential rising and decay phases at 97.5% of amplitude, enlarged in the *Insert*, in which, horizontal magenta line denotes the peak width (double-headed arrow), vertical blue line indicates the peak time point. *Decay* time was defined as the time interval from the peak to the 36.8% of amplitude. **b.** Analysis of excitatory potential summation ratio (*upper*), peak width (*middle*) and decay time (*lower*). **c.** Sample traces of coincidence detection at Δt = 0 and 4 ms. **d.** Sample raster plot of AP firing. Ticks denote APs. **e.** Normalized AP probability fitted with a Gaussian function, showing a significantly narrowed half-height width in KO mice, with comparable centers and amplitudes between the two fit curves (Supplementary Table 1). For clarity, only the half-height widths were shown on the figure (horizontal lines). **f.** Coincidence detection time window derived from Gaussian fits of normalized AP probability from individual cells. **g**–**j.** Same as (**b**, **c**, **e**, **f**), but in the presence of RyR stabilizer S107. Note that S107 restores excitatory potential summation and coincidence detection in *Fmr1* KO subicular neurons. *, *p* < 0.05; **, *p* <0.01; ns, not significant.

We next asked how impaired excitatory potential summation disrupts coincidence detection in KO mice. The same protocol as described above was used, except that the current intensity was gradually increased to achieve ∼50% probability of AP firing when the two inputs were coincident (Δt = 0 ms, Fig. 4c, d). For better comparison across cells, AP probability was normalized to the probability at the coincident time point. The normalized AP probability data were fitted with a Gaussian function (Fig. 4e). We observed a significantly narrower Gaussian fit in KO mice (Fig. 4e), with comparable centers and amplitudes (Supplementary Table 1), showing that the coincidence detection window was significantly narrower in the KO mice (Fig. 4f). These findings demonstrate that the reduced excitatory potential summation impairs temporal information integration in the KO mice.

Given our findings that RyR stabilizer S107 restored input resistance and excitability defects, we sought to determine whether S107 can also rescue excitatory potential summation and coincidence detection. We observed that S107 eliminated the genotypic differences in excitatory potential summation, as evidenced by the summation ratio, peak width and decay time (Fig. 4g). Furthermore, this treatment effectively rescued the narrower coincidence detection window in KO mice (Fig. 4h–j).

Collectively, our results suggest that, in the absence of FMRP, leaky RyRs excessively amplify CICR, which acts via SK channels to reduce input resistance ultimately impairing temporal summation and coincidence detection in subicular neurons. Our finding that acute pharmacological stabilization of RyRs is sufficient to normalize dysregulated excitability and signal processing defects in subicular neurons highlights its therapeutic potential.

## Discussion

Our results demonstrate that FMRP regulates excitability and signal integration in subicular neurons through the Ca_T_–RyR–SK signaling pathway. Under normal conditions, FMRP stabilizes the RyR complex to regulate CICR, thereby ensuring appropriate amplification of Ca^2+^ signals from Ca_T_ channels, fine-tuning SK channel activation. In *Fmr1* KO neurons, although Ca_T_ channel function is preserved, exaggerated CICR over-amplifies Ca^2+^ signals, causing excessive activation of SK channels. This, in turn, decreases input resistance and ultimately reduces neuronal excitability, impairs temporal summation, and narrows the coincidence-detection window. These defects are driven by a leaky state of RyRs in the absence of FMRP. Exogenous RyR stabilizer S107, which enhances the binding of FKBP to RyRs, is sufficient to rescue the dysregulated excitability, excitatory potential summation, and coincidence detection. Our results thus uncover a previously unknown function of FMRP as RyR-stabilizer, through which FMRP controls CICR and modulates Ca_T_–RyR–SK signaling that determines subicular neuron excitability and signal processing.

### Ca_T_–RyR–SK triad acts as a gatekeeper of neuronal excitability and signal integration

Our results show that in subicular neurons, the initial Ca^2+^ influx through Ca_T_ channels triggers RyR-mediated CICR to activate nearby SK channels. This spatiotemporal regulation of Ca^2+^ signaling is essential for maintaining normal excitability and signal integration. Given that BK channels regulate AP duration and are also activated by intracellular Ca^2+^ ^29^, our findings raise the question of why AP duration remains unaffected in subicular neurons of KO mice. One plausible explanation is that SK channels are approximately 10-fold more sensitive to Ca^2+^ than BK channels^36^. If BK and SK channels are located within the same Ca^2+^ domain, the Ca^2+^ concentration within this domain may be sufficient to activate SK channels but remains below the threshold required for BK channel activation. Alternatively, BK channels could be situated outside the affected Ca^2+^ domains. This is the case, for instance, in cerebellar Purkinje cells, where BK channels are directly activated by Ca^2+^ influx through P/Q-type Ca^2+^ channels, whereas SK channel activation requires CICR, which amplifies the initial Ca^2+^ signal from P/Q-type Ca^2+^ channels^43^. The distinct Ca^2+^ sensitivities and gating kinetics separate the contributions of SK and BK channels in regulating neuronal excitability and signal processing. Specifically, the rapid activation/inactivation kinetics and relatively low Ca^2+^ sensitivity of BK channels enable their activation during an AP as it drives a steep and robust Ca^2+^ elevation, thereby contributing to rapid membrane repolarization. As a result, BK channels play a key role in shaping the AP waveform itself, particularly its duration and the fast afterhyperpolarization^44^. In contrast, the slower gating kinetics and higher Ca^2+^ sensitivity of SK channels favor their contribution to the medium and slow afterhyperpolarization, thereby allowing SK channels to play a major role in regulating neuronal firing patterns and frequency^45,46^.

Our findings establish a signaling cascade governed by tightly coordinated coupling: Ca_T_ channels supply the initial trigger Ca^2+^ to RyRs, which subsequently amplify and fine-tune these localized Ca^2+^ transients via CICR. This amplified Ca^2+^ signal then engages SK channels, acting as the final effectors, to reduce input resistance and decrease the membrane potential. By linking Ca^2+^ influx and intracellular Ca^2+^ amplification to the modulation of intrinsic membrane properties, this functional Ca_T_–RyR–SK triad acts as a critical gatekeeper of neuronal excitability and signal integration, providing a precise mechanism to shape neuronal processing functions.

### FMRP regulation of RyR-mediated CICR

How FMRP regulates RyR activity remains largely unexplored. Given the multifaceted cellular roles of FMRP, it may modulate RyR function at multiple levels, including RyR expression/translation, post-translational modifications, and protein-protein interactions, thereby controlling RyR abundance and gating properties. Loss of FMRP could consequently disrupt these regulatory mechanisms and shift RyRs toward a leaky state. Our results show that RyR stabilizer S107 is sufficient to restore neuronal excitability and signal integration in the absence of FMRP. In contrast, treatment of WT subicular neurons with a low concentration of ryanodine, which drives RyRs into a partially open state, phenocopied the excitability defects observed in KO mice. Together, these findings suggest that FMRP may function as native RyR stabilizer to tune RyR-mediated CICR. Moreover, our observation that re-introduction of FMRP_1-297_ to KO neurons rescues the excitability defects in a rapid, translation-independent manner suggests that this phenomenon is likely mediated by protein-protein interactions. However, further studies are needed to determine whether FMRP interacts directly with RyR subunits or via RyR-associated regulatory proteins to stabilize RyR channels. Considering that intracellular store-mediated Ca^2+^ signaling is essential for a wide range of neuronal functions^47–49^, regulating processes ranging from neuronal excitability and synaptic transmission to gene transcription, mitochondrial metabolism, and cellular homeostasis^47–49^, defects in RyR-mediated CICR may have widespread consequences in FXS.

### CICR and signal processing

EPSP summation and coincidence detection are fundamental mechanisms underlying neuronal information processing^22,37,38^. EPSP summation reflects how effectively a neuron integrates synaptic inputs to depolarize the membrane, and coincidence detection reflects how efficiently this depolarization drives the membrane potential to threshold and initiates a spike^50^. The likelihood of synaptic inputs successfully evoking an AP (ie, coincidence detection) is determined by the integrated EPSP amplitude, peak width and decay kinetics^27,50^. Consequently, in subicular *Fmr1* KO neurons, a shortened peak width and faster EPSP decay result in a narrower coincidence detection time window, impairing this critical information processing function.

Input resistance is a key determinant of the membrane time constant and EPSP decay kinetics^39–41^. In *Fmr1* KO subicular neurons, RyR-mediated CICR exaggerates SK channel activation thereby reducing input resistance, which in turn accelerates EPSP decay and reduces EPSP summation. These findings suggest that RyR-mediated CICR not only shapes intrinsic excitability but also regulates synaptic integration through coupling of activity-dependent Ca^2+^ signals to SK-channel activation, serving as a critical link between intracellular Ca^2+^ dynamics and integration of synaptic inputs. Notably, the narrower coincidence detection window in *Fmr1* KO mice does not represent higher precision; rather it reduces temporal integration of physiologically-relevant coincident signals. Since subicular cells receive convergent inputs from both CA1 and entorhinal cortex and these two afferents are rarely perfectly synchronous^14,51^, their effective integration requires a sufficiently broad temporal window. Consequently, a narrower coincidence detection window may degrade circuit computations in the subiculum. Given that neurons typically receive inputs from multiple cortical layers or brain regions, impairments in the coincidence detection window within central nervous system may have widespread implications in FXS.

It is well established that hippocampal sharp-wave ripples (SWRs) promote memory consolidation, thereby stabilizing newly encoded experiences into persistent memories^17,18,52^. SWRs preferentially recruit subicular bursting cells, positioning these neurons as a key computational hub for integrating, transforming and routing memory-related information from the hippocampus to downstream cortical regions^52,53^. Thus, impaired signal integration in subicular bursting cells could disrupt the processing of SWR-associated information and, consequently, compromise memory consolidation, retrieval, and memory-guided navigation^54,55^. In the present study, we found that RyR stabilizer S107 fully rescues dysregulated excitability and signal integration, identifying the RyR-mediated CICR as a potential therapeutic target to restore impaired information processing in FXS.

## Methods

### Animals and slice preparation

*Fmr1* KO and WT control mice were obtained from The Jackson Laboratory. Slices were prepared as previously described ^26^. In brief, male 21–23-day-old mice were used. After being deeply anesthetized with CO_2_, mice were decapitated and their brains were dissected out in ice-cold saline containing the following (in mm): 130 NaCl, 24 NaHCO_3_, 3.5 KCl, 1.25 NaH_2_PO_4_, 0.5 CaCl_2_, 5.0 MgCl_2_, and 10 glucose, pH 7.4 (saturated with 95% O_2_ and 5% CO_2_). Horizontal hippocampal slices (350 μm) were cut using a vibrating microtome (Leica VT1100S)^56^. Slices were initially incubated in the above solution at 35°C for 1 h for recovery and then kept at room temperature (∼23°C) until use. All animal procedures were in compliance with the US National Institutes of Health Guide for the Care and Use of Laboratory Animals, and conformed to Washington University Animal Studies Committee guidelines.

### Action potential recording

AP recording using a MultiClamp 700B amplifier (Molecular Devices) was made from subicular bursting cells with infrared video microscopy and differential interference contrast optics (Olympus BX51WI). The subiculum is immediately adjacent to CA1 (Fig. 1a); however, unlike CA1, which contains a well-defined pyramidal cell layer, subicular cells are diffusely distributed. Bursting cells were identified among the pyramid-like cells scattered throughout the subiculum based on their characteristic burst-firing properties, defined by an initial firing frequency >100 Hz. All of the recordings were conducted at near-physiological temperature (33–34°C). The recording electrodes were filled with the following (unless stated otherwise) (in mM): 130 K-gluconate, 10 KCl, 0.1 EGTA, 2 MgCl_2_, 2 ATPNa_2_, and 10 HEPES (pH 7.2). The extracellular solution contained (in mM): 125 NaCl, 24 NaHCO_3_, 3.5 KCl, 1.25 NaH_2_PO_4_, 2 CaCl_2_, 1 MgCl_2_, and 10 glucose, pH 7.4 (saturated with 95% O_2_ and 5% CO_2_). APs were evoked by a ramp-current injection (increasing rate 0.15 pA/ms, Fig. 1b) with a hyperpolarizing onset (−50 pA for 50 ms).

### Measurement of AP parameters

The AP parameters were determined only from the first APs to avoid the influence from cumulatively inactivating voltage-gated ion channels. AP threshold was defined as the voltage at the voltage trace turning point corresponding to the first peak of third-order derivative of AP trace^26,57^. AP rheobase was determined as current difference between the point at which the current ramp crossed the 0-current baseline and threshold point. Rheobase charge transfer was the integration of the current over the time interval from the point of current ramp crossing 0-current baseline to the first AP threshold. AP duration was defined as the time interval between AP rising and falling phases at a membrane potential of −10 mV. AP rise rate was defined as the maximal rate during AP rising phase. AP rise or fall time was defined as the duration between 10%–90% AP amplitude of rising or falling phase. AP amplitude was the voltage difference between threshold point and AP peak. AP count was defined as the total number of AP within 1.5 s duration, beginning at the point of current ramp crossing 0-current baseline. AP count per burst was defined as the number of APs within the first burst. The initial AP interval was defined as time interval between the peaks of 1st and 2nd APs, and only measured from the first burst for each trace. All data were averaged over 5–8 trials for each cell.

### Measurement of resting membrane potential, capacitance and input resistance

Resting membrane potential (RMP) was measured immediately after whole-cell formation. Cell capacitance is determined by the amplifier’s auto whole-cell compensation function with slightly manual adjustment to optimize the measurement if needed. The input resistance was estimated from the ramp-current evoked AP traces: linear fitting 5-mV voltage interval with the corresponding ramp-current input during hyperpolarizing (from 2 to 7 mV below RMP) or depolarizing (from 5 to 10 mV above RMP) segments.

### Measurement of Ca_T_ currents and the resulting SK currents

For recording Ca_T_ currents and the resulting SK currents, we first identified bursting cells and then a cocktail of blockers/antagonists (μM: 50 APV, 10 DNQX, 10 MPEP, 5 Gabazine, 2 CGP55845; 10 Paxilline, 0.5 TTX; and mM: 2 TEA, 2 CsCl) were add in the bath solution, which isolated cells from circuit and also blocked BK and voltage-gated Na^+^ channels, as well as other irrelevant background conductances. Ca_T_ current was elicited by depolarizing cell to −40 mV preceded by a prepulse to −90 mV for 1000 ms, the resulting SK current was isolated by apamin (300 nM) and then T-type Ca^2+^ current was isolated by Z944 (2 μM) through subtraction method, sequentially. For evoking a relative smaller Ca_T_ current, the preceded −90 mV prepulse was omitted.

### Intracellular agent application

For comparisons between basal state and interventions within the same cells, S107 or FMRP_1-297_ was introduced into neurons through the recording pipettes using a microperfusion system (Bioscience Tools)^25^. Only recordings in which AP amplitude did not show significant rundown within 20 min following intracellular application of the agent were included in the analysis (Figs. 1h–s, 3m–r, 4g–j; Supplementary Fig. 2a–f).

### Determination of excitatory potential summation and coincidence detection

Excitatory potential was performed by injecting excitatory postsynaptic current (EPSC)-like stimulation (reversing the polarity of a previously recorded EPSC from WT bursting cell, Fig. 4a) via recording pipettes to evoke excitatory potential. Briefly, two equal size EPSC-like currents with different intervals (Δt = 0, ±2, ±4, ±8 and ±16; Δt > 0, input 1 preceding input 2, and Δt < 0, input 1 following input 2) were injected from recording pipettes to evoke a summated excitatory potential. The amplitude of EPSC-like current was adjusted to evoke a ∼10 mV excitatory potential when two inputs were coincidental (Δt = 0 ms), and this current intensity was kept for the same cell. For better comparison across cells, the RMP was set to −65 mV (by constant current injection, if needed). We measured the summation ratio, peak width and decay time of excitatory potentials ^27^. The summation ratio was defined as the quotient of the amplitude of the summated excitatory potential to that of a single EPSC-evoked potential. Peak width was defined as the time interval between rising and decay parts of the summated excitatory potential measured at 97.5% of its peak amplitude. Decay time was defined as the interval from the peak of the summated excitatory potential to the time point at which its amplitude decayed to 36.8% of the peak amplitude. Data were averaged over 10–15 trials for each cell. For Determination of coincidence detection, the same protocol was used, except that the current intensity was gradually increased to achieve ∼50% probability of AP firing when the two inputs were coincident (Δt = 0 ms, Fig. 4c), and AP probabilities were normalized to that of Δt = 0 ms, which were then fitted by Gaussian function. The coincidence detection time window was defined as the half-height width of the Gaussian fit.

### Statistics and reproducibility

The AP parameters, Ca_T_ currents, SK currents, excitatory potential summation and coincidence detection were analyzed by custom-written codes in Matlab. All figures were made in Origin or Matlab. Data are presented as mean ± SEM. Statistical analyses were performed using Student’s *t*-tests (unpaired or paired as appropriate) for comparisons of means between two groups, one-way analysis of variance (ANOVA) for comparisons of means of multiple groups (≥3), analysis of covariance (ANCOVA) for comparisons of linear regression models, and the extra sum-of-squares *F*-test for comparisons of Gaussian fits. Statistical significance was set at *p* < 0.05. The n was number of cells tested, which was from at least 3 different mice at different dates for each condition.

## Data and code availability

- This paper does not report standardized data types. All data reported in this paper will be shared by the lead contact upon request.
- This paper does not report standalone custom code. MATLAB was used to appropriately organize, process, and analyze data, and the corresponding routines are available from the lead contact upon request.
- Any additional information required to reanalyze the data reported in this paper is available from the lead contact upon request.

## Acknowledgements

This project was supported by NINDS R35 NS111596 (V.A.K.). We thank Yuhan Deng for creating schematic illustrations of Fig. 4a and Supplementary Fig. 4p in BioRender, and assistance with the data analysis and word editing.

## Author contributions

Conceptualization: P.-Y.D. and V.A.K.; methodology: P.-Y.D. and V.A.K.; investigation and data analysis: P.-Y.D.; writing: P.-Y.D. and V.A.K.; visualization: P.-Y.D.; supervision: V.A.K.; funding acquisition: V.A.K.

## Additional information

Four supplementary figures and one supplementary table

## Supplementary figure legends

**Supplementary Fig. 1.**
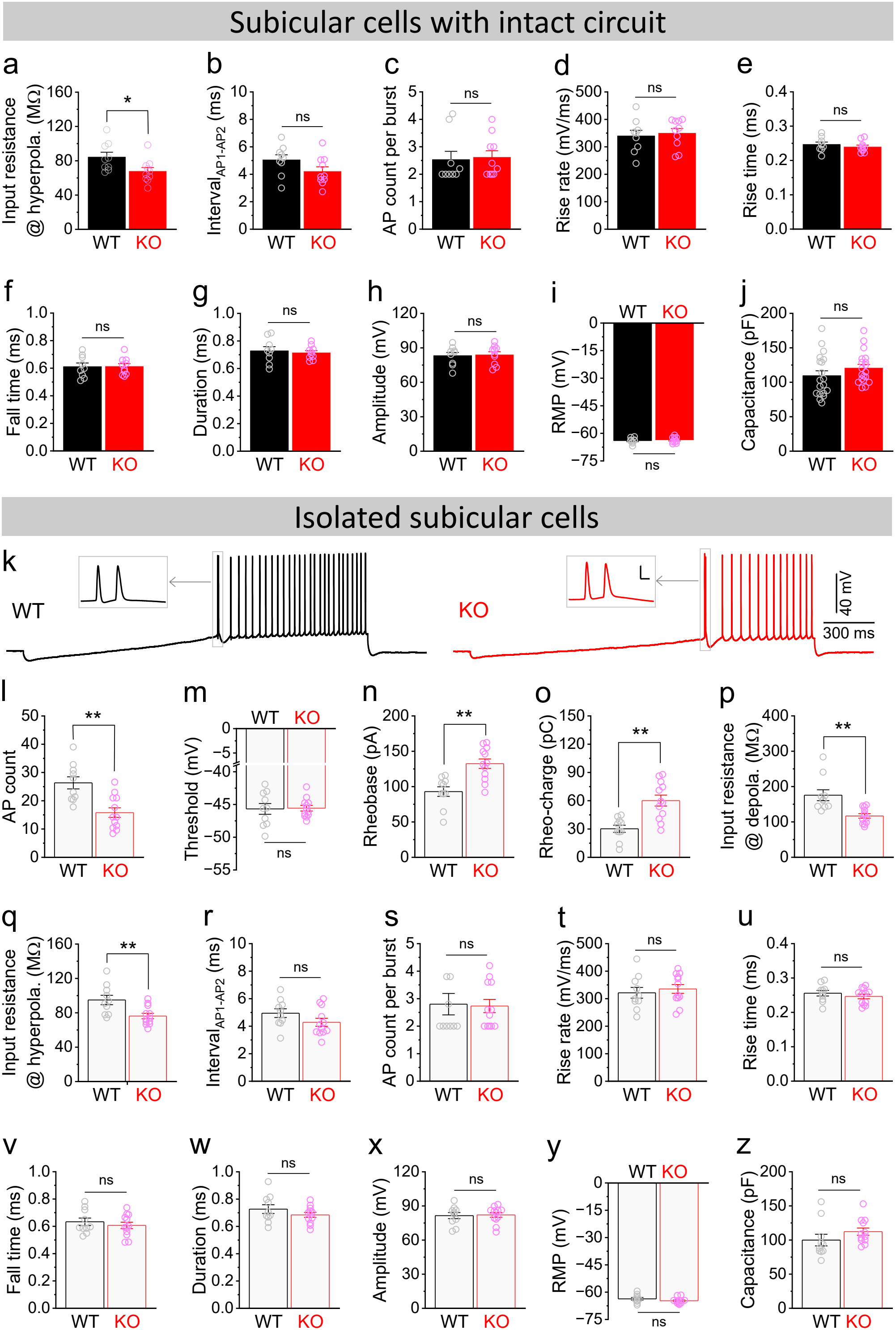
AP parameters and passive membrane properties of subicular cells (related to Fig. 1). **a**–**j.** Excitability metrics of subicular neurons in an intact circuit. Input resistance at hyperpolarizing potentials (**a**), AP interval between 1st and 2nd APs within a burst (**b**), number of APs within a burst (**c**), maximal rising speed of AP (**d**), AP rise time (**e**), fall time (**f**), duration (**g**), amplitude (**h**), resting membrane potential (RMP, **i**), and membrane capacitance (**j**). **k**–**z.** Excitability metrics of subicular cells pharmacologically isolated from circuit activity. Sample AP traces (**k**; *inserts* showing the bursts; scale bars: 2 ms and 30 mV), number of AP (**l**), voltage threshold (**m**), rheobase (**n**), rheobase charge transfer (**o**), input resistance at depolarizing (**p**) state. Input resistance at hyperpolarizing potentials (**q**), AP interval between 1st and 2nd APs within a burst (**r**), number of APs within a burst (**s**), maximal rising speed of AP (**t**), AP rise time (**u**), fall time (**v**), duration (**w**), amplitude (**x**), resting membrane potential (**y**), and membrane capacitance (**z**). *, p < 0.05; **, p <0.01; ns, not significant.

**Supplementary Fig. 2.**
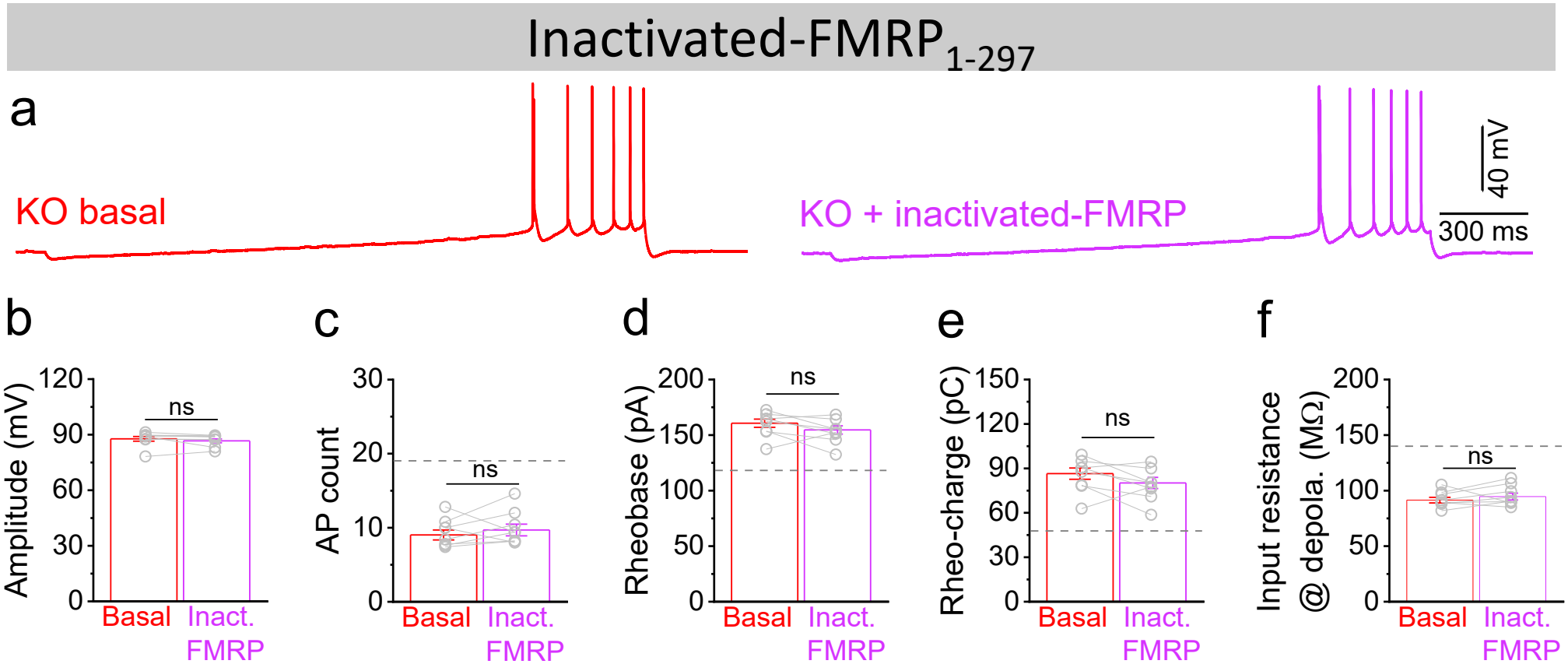
Heat-inactivated FMRP_1-297_ fails to normalize excitability defects in *Fmr1* KO neurons (related to Fig. 1). **a**–**f.** Effect of heat-inactivated _FMRP1-297_ on excitability. Sample traces (**a**), AP amplitude before and 20-min after heat-inactivated FMRP_1-297_ dialysis (**b**), number of APs (**c**), rheobase (**d**, **e**), and input resistance (**f**) in KO mice. For reference, dashed lines in (**c**–**f**) indicate basal WT mean values (from Fig. 1c, 1e–g), showing that heat-inactivated FMRP_1-297_ failed to restore excitability of subicular cells from KO mice. ns, not significant. Line-connected circle pair denotes measurements from the same cell before and 20 min after heat-inactivated FMRP_1-297_.

**Supplementary Fig. 3.**
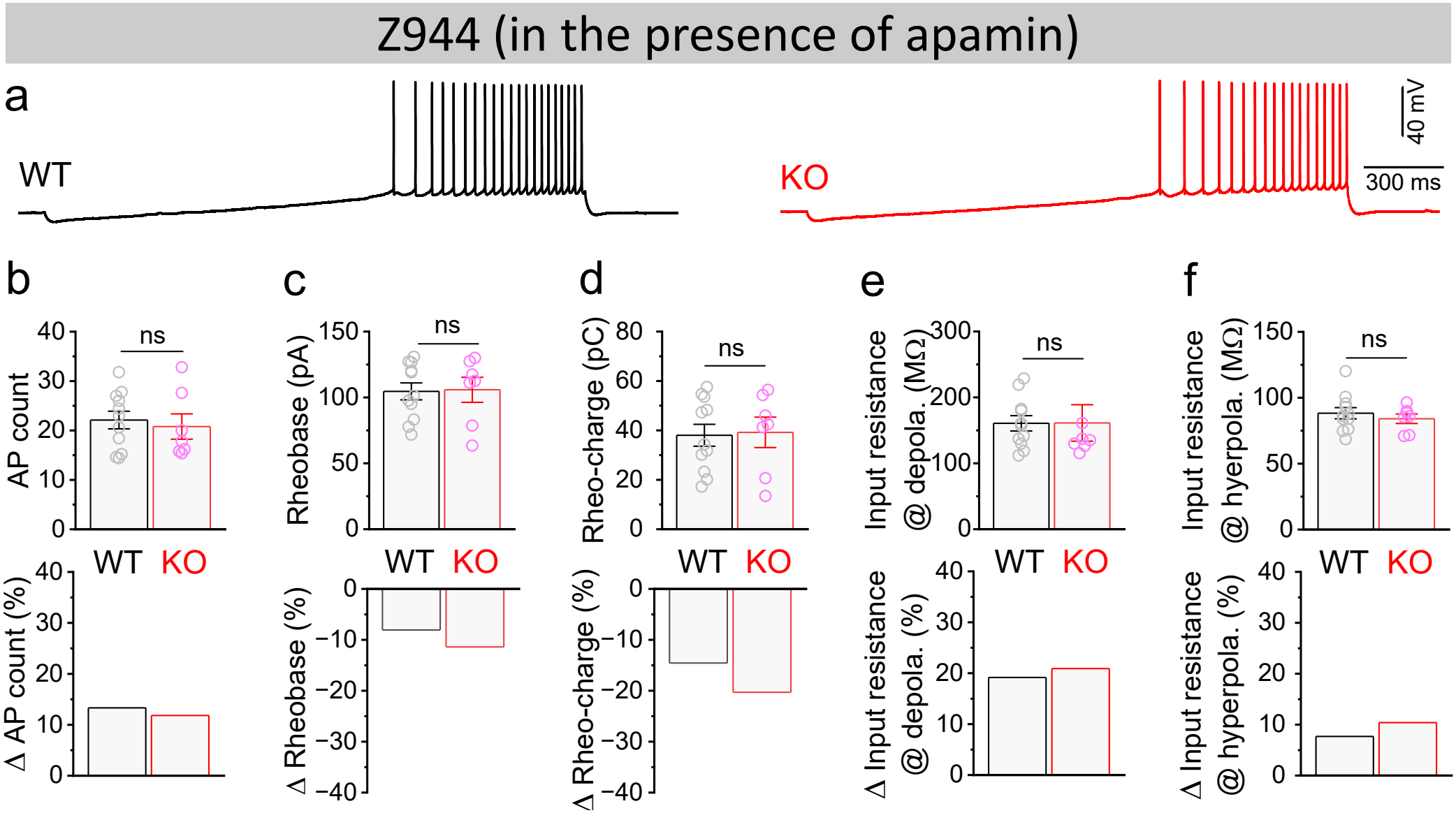
SK channels are the primary effectors of Ca_T_ channel activation in modulating subicular neuron excitability (related to Fig. 2). **a**–**f.** Sample AP traces (**a**). In the presence of apamin, Z944 had comparable effects on both genotypes, as evidenced by the absolute values (*upper panel*) and Z944-caused relative changes (*lower panel*) in the number of APs (**b**), rheobase (**c**, **d**), and input resistance (**e**, **f**). Here, Z944-caused changes are relative to those in the presence of apamin. ns, not significant.

**Supplementary Fig. 4.**
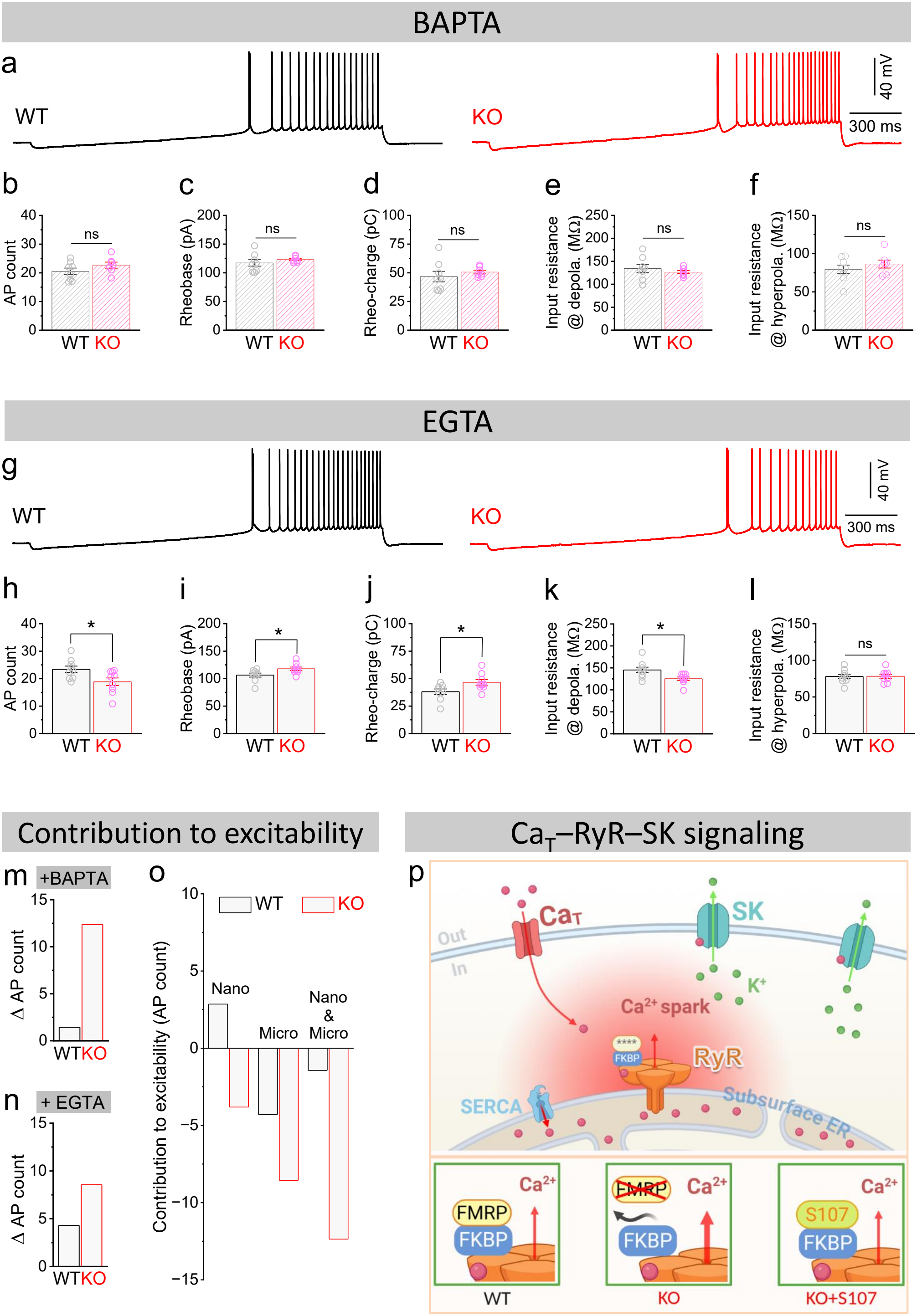
The Ca_T_–RyR–SK triad forms a functional Ca^2+^ signaling pathway (related to Fig. 3). **a**–**f.** Fast Ca^2+^ chelator BAPTA eliminated genotypic differences in excitability of subicular cells. Sample AP traces (**a**); number of APs (**b**); rheobase (**c**, **d**); input resistance (**e**, **f**). **g**–**l.** Same as (**a**–**f**), but for the slower Ca^2+^ chelator EGTA. **m**–**n.** Changes in AP count in response to BAPTA (**m**) or EGTA (**n**), calculated within each genotype by subtracting the mean AP count in the presence of the chelator (**b**, **h**) from without chelator (Fig. 1c). **o.** Relative contributions of “nanoscale” (Nano), “microscale” (Micro) and both Ca^2+^ signaling (Nano & Micro) to neuronal excitability. BAPTA chelates both nanodomain and microdomain Ca^2+^, whereas EGTA presumably selectively eliminates microdomain Ca^2+^ while leaving nanodomain signaling intact; relative contributions were derived by subtraction. **p.** Schematic of the CaT–RyR–SK signaling pathway. RyRs localize to the membrane of the subsurface ER, a specialized compartment directly beneath the plasma membrane where Ca_T_ and SK channels reside. Ca^2+^ influx from Ca_T_ channels triggers RyR-mediated CICR to amplify Ca^2+^ signals (Ca^2+^ spark, *upper panel*). For illustration, two SK channels are depicted at varying distances from the Ca^2+^ source to represent a broad nano-to-micro range signaling. Lower panels illustrate three conditions: WT (*lower left*), KO (*lower middle*) and KO treated with S107 (KO + S107; *lower right*). For clarity, only one Ca^2+^ ion (red sphere) and one FKBP molecule are shown bound to a single RyR subunit, although functional RyR tetramers contain four equivalent subunits. Under physiological conditions (*lower left*), FMRP promotes FKBP association with RyR, stabilizing the closed state of the channel and preventing RyRs leak. Note that the depicted position of FMRP is schematic; whether it binds directly to RyR or indirectly via FKBP remains to be determined. In the absence of FMRP (*lower middle*), FKBP dissociates more readily from RyR (curved arrow), destabilizing the closed state and leading to aberrant Ca^2+^ leak and exaggerated CICR (wide red arrow). The RyR stabilizer S107 (*lower right*) preserves FKBP–RyR association, restoring closed-state stability and preventing aberrant Ca^2+^ leak in KO mice. *, *p* < 0.05; ns, not significant.

**Summplemenary Table 1.**
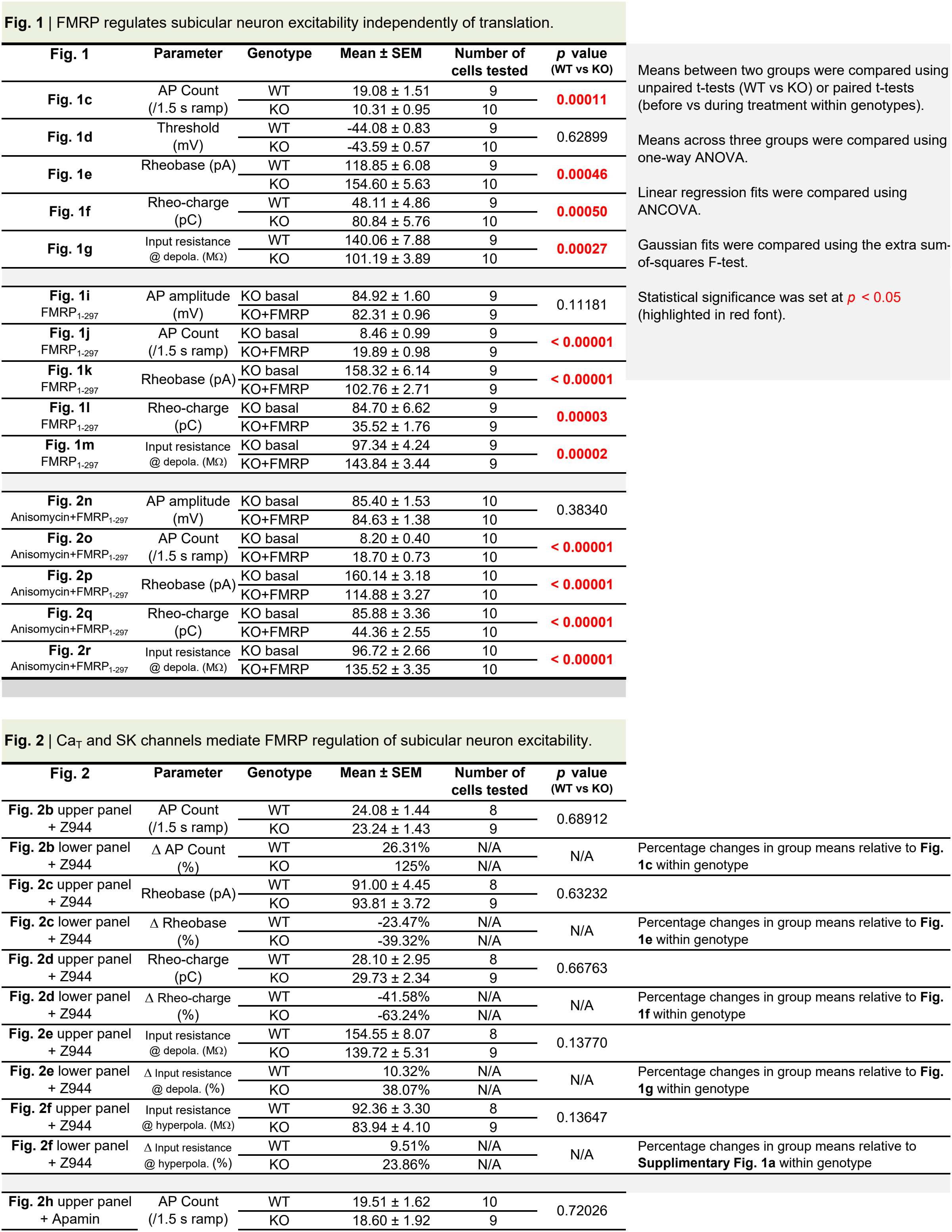
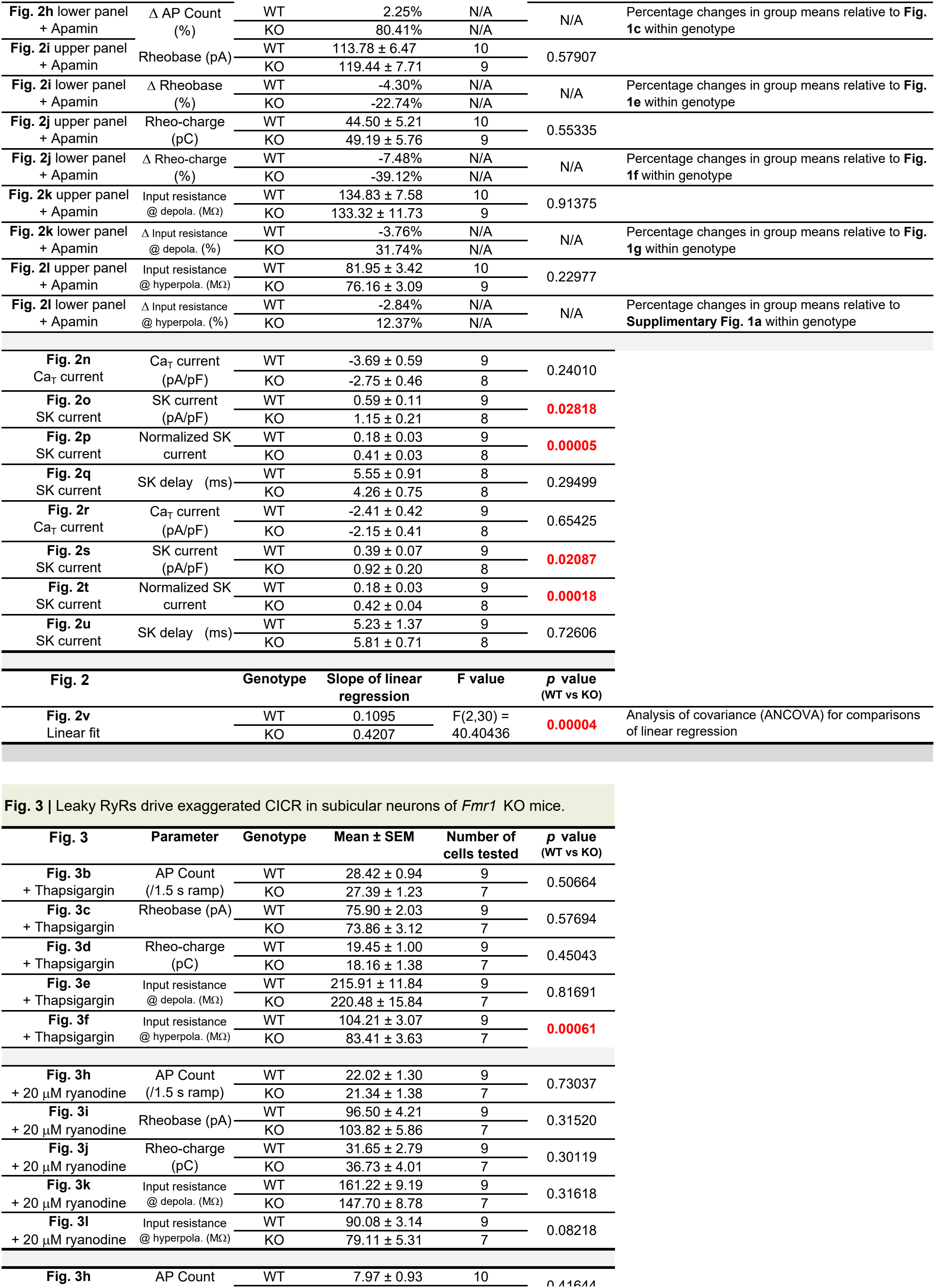
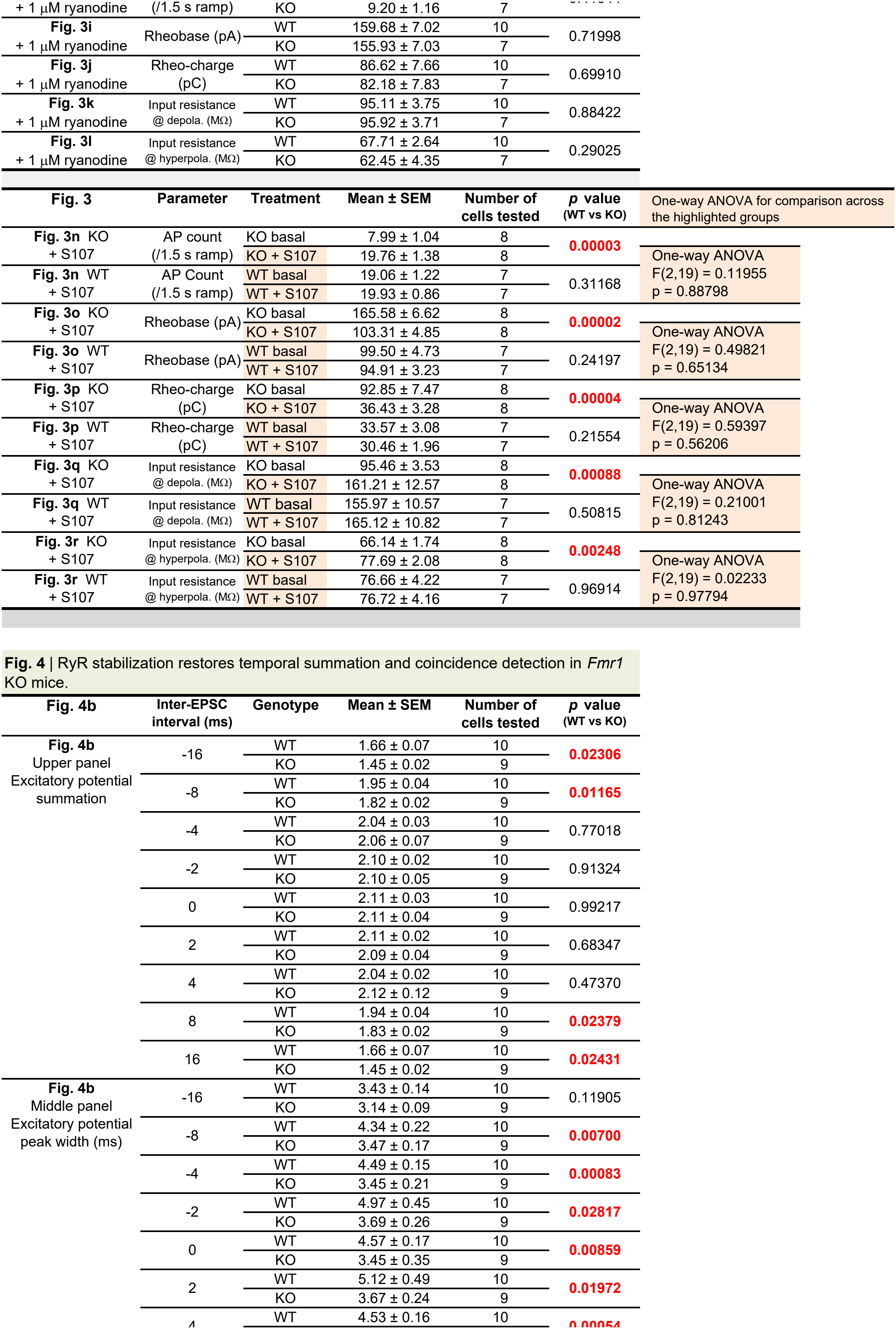
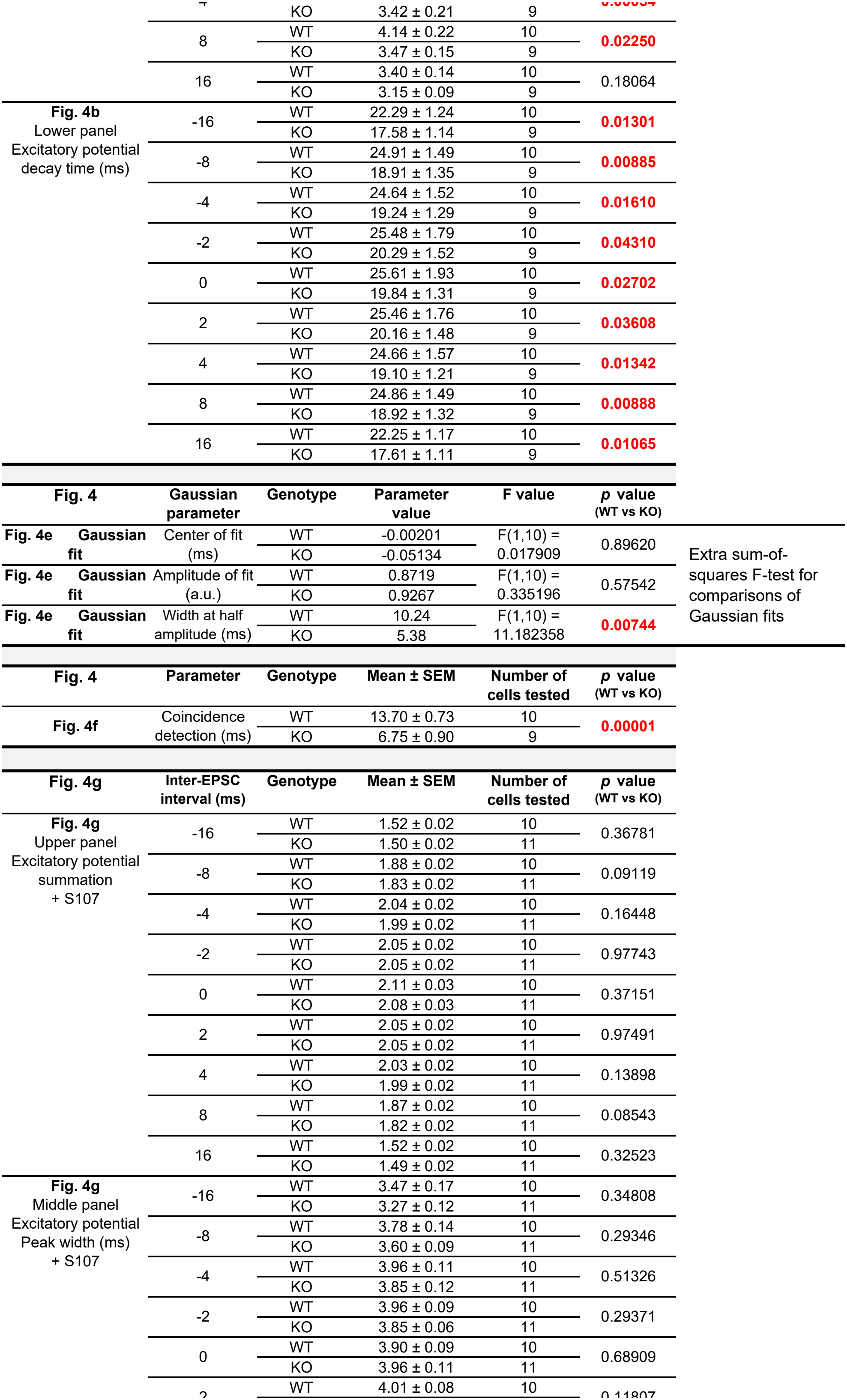
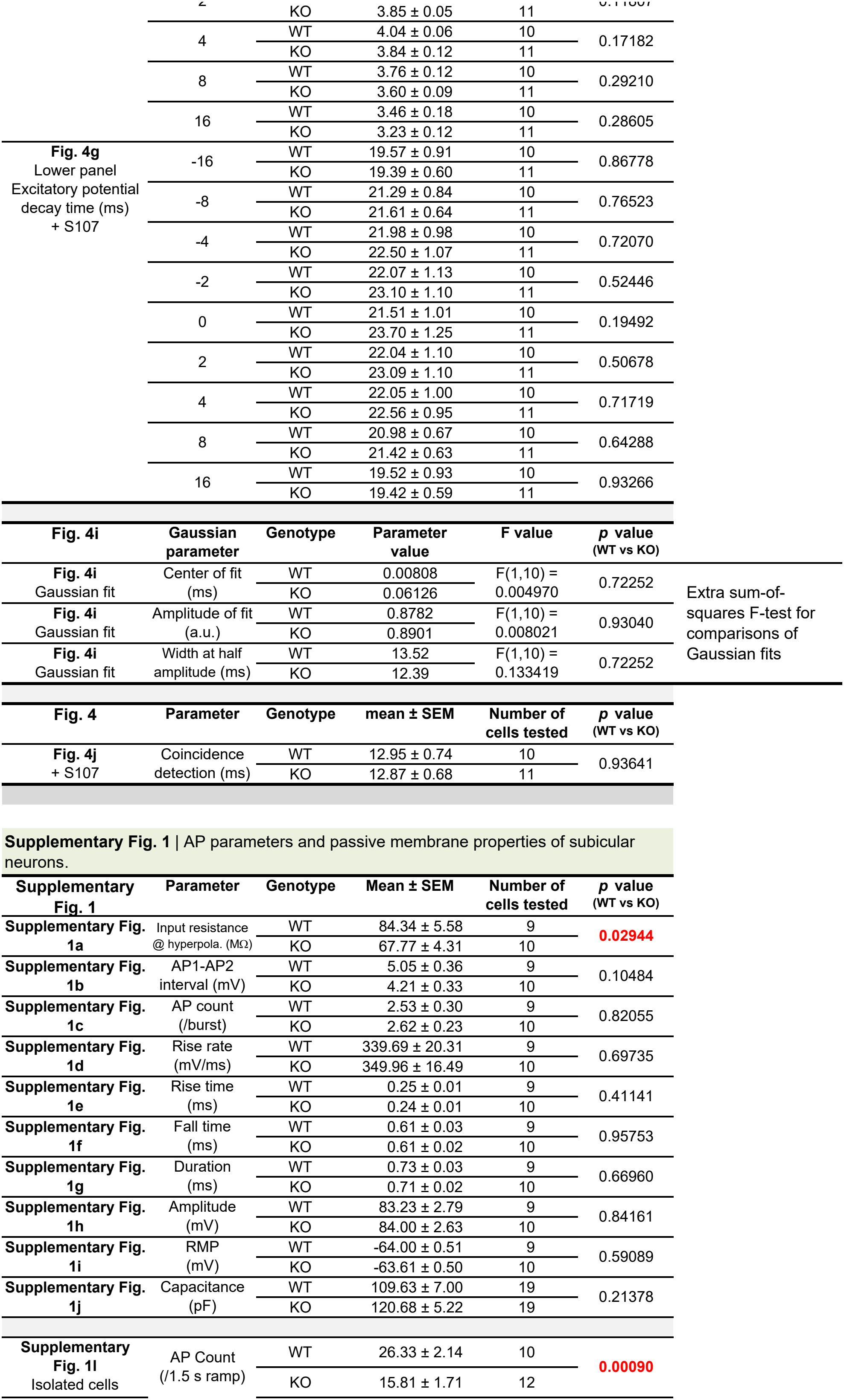
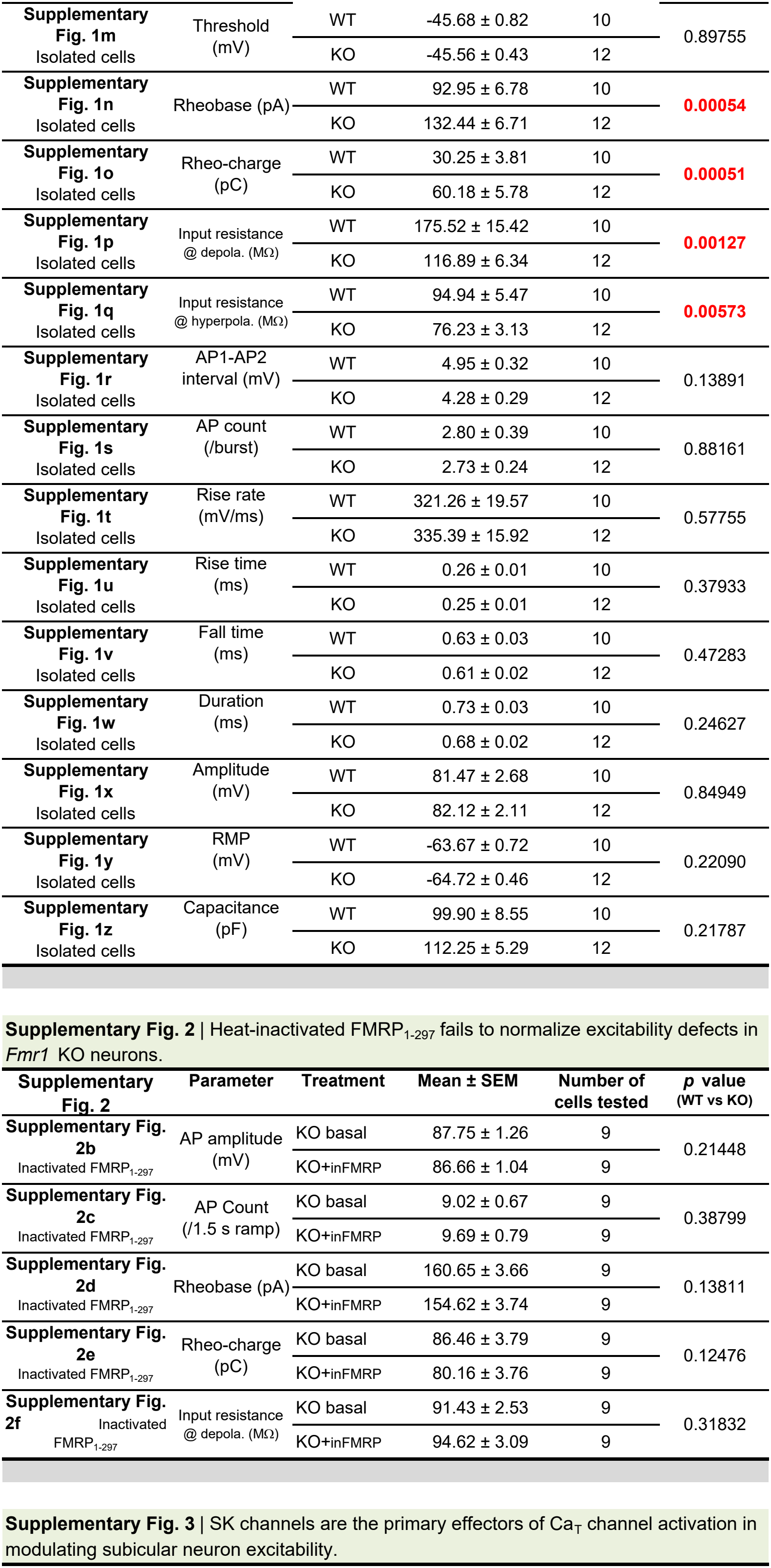
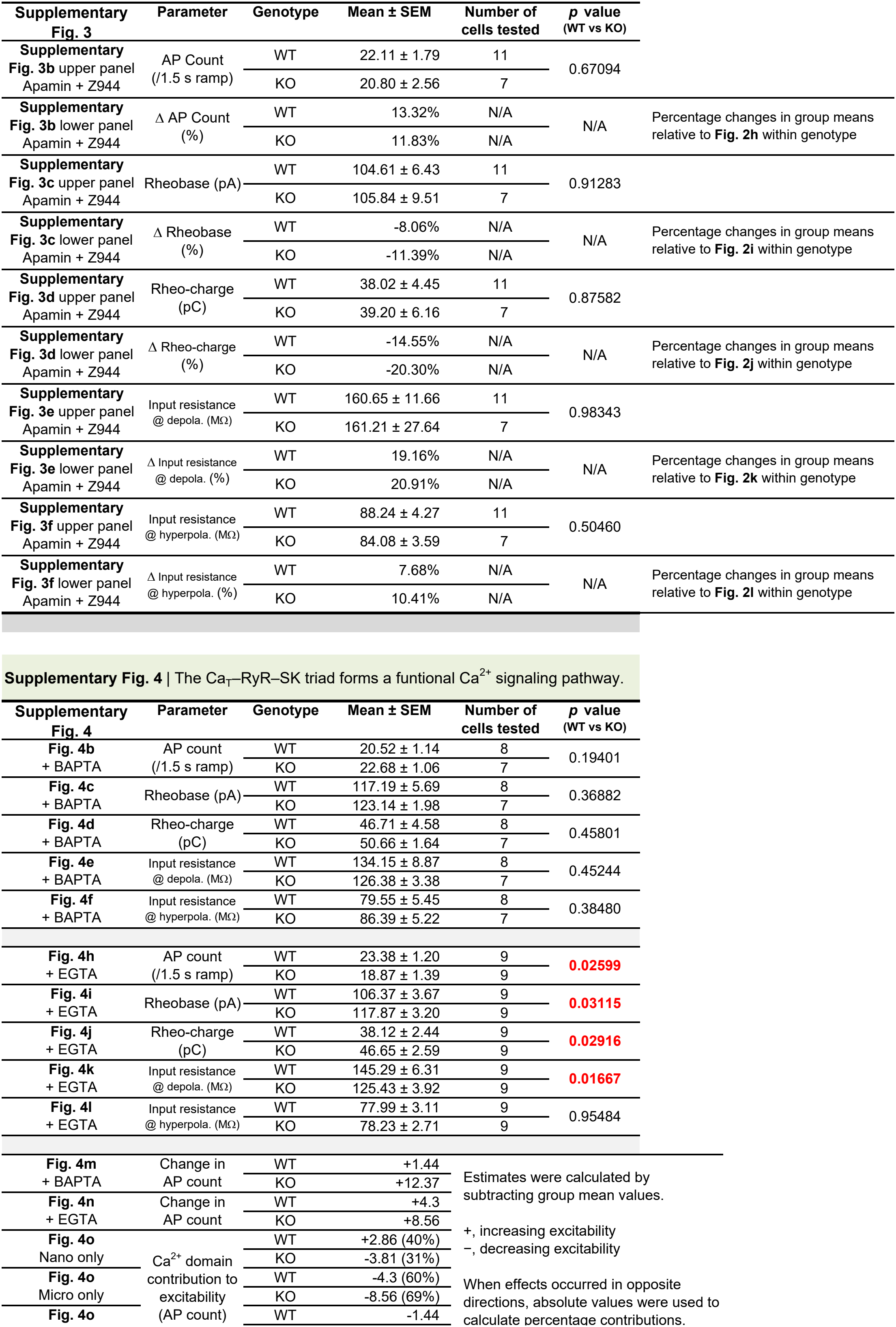
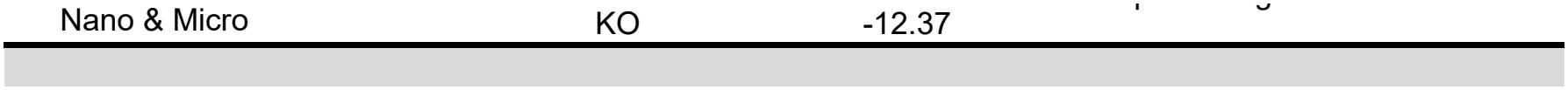
Statistical data for Figs. 1–4 and Supplementary Figs. 1–4.

| **Fig. 1** \| FMRP regulates subicular neuron excitability independently of translation. |  |  |  |  |  |  |
| **Fig. 1** | **Parameter** | **Genotype** | **Mean ± SEM** | **Number of cells tested** | ***p* value<br>(WT vs KO)** | Means between two groups were compared using unpaired t-tests (WT vs KO) or paired t-tests (before vs during treatment within genotypes).<br>Means across three groups were compared using one-way ANOVA.<br>Linear regression fits were compared using ANCOVA.<br>Gaussian fits were compared using the extra sum-of-squares F-test.<br>Statistical significance was set at *p* < 0.05 (highlighted in red font). |
|---|---|---|---|---|---|---|
| **Fig. 1c** | AP Count<br>(/1.5 s ramp) | WT | 19.08 ± 1.51 | 9 | **0.00011** |  |
|  |  | KO | 10.31 ± 0.95 | 10 |  |  |
| **Fig. 1d** | Threshold<br>(mV) | WT | -44.08 ± 0.83 | 9 | 0.62899 |  |
|  |  | KO | -43.59 ± 0.57 | 10 |  |  |
| **Fig. 1e** | Rheobase (pA) | WT | 118.85 ± 6.08 | 9 | **0.00046** |  |
|  |  | KO | 154.60 ± 5.63 | 10 |  |  |
| **Fig. 1f** | Rheo-charge<br>(pC) | WT | 48.11 ± 4.86 | 9 | **0.00050** |  |
|  |  | KO | 80.84 ± 5.76 | 10 |  |  |
| **Fig. 1g** | Input resistance<br>@ depola. (MΩ) | WT | 140.06 ± 7.88 | 9 | **0.00027** |  |
|  |  | KO | 101.19 ± 3.89 | 10 |  |  |
| **Fig. 1i**<br>FMRP<sub>1-297</sub> | AP amplitude<br>(mV) | KO basal | 84.92 ± 1.60 | 9 | 0.11181 |  |
|  |  | KO+FMRP | 82.31 ± 0.96 | 9 |  |  |
| **Fig. 1j**<br>FMRP<sub>1-297</sub> | AP Count<br>(/1.5 s ramp) | KO basal | 8.46 ± 0.99 | 9 | **< 0.00001** |  |
|  |  | KO+FMRP | 19.89 ± 0.98 | 9 |  |  |
| **Fig. 1k**<br>FMRP<sub>1-297</sub> | Rheobase (pA) | KO basal | 158.32 ± 6.14 | 9 | **< 0.00001** |  |
|  |  | KO+FMRP | 102.76 ± 2.71 | 9 |  |  |
| **Fig. 1l**<br>FMRP<sub>1-297</sub> | Rheo-charge<br>(pC) | KO basal | 84.70 ± 6.62 | 9 | **0.00003** |  |
|  |  | KO+FMRP | 35.52 ± 1.76 | 9 |  |  |
| **Fig. 1m**<br>FMRP<sub>1-297</sub> | Input resistance<br>@ depola. (MΩ) | KO basal | 97.34 ± 4.24 | 9 | **0.00002** |  |
|  |  | KO+FMRP | 143.84 ± 3.44 | 9 |  |  |
| **Fig. 2n**<br>Anisomycin+FMRP<sub>1-297</sub> | AP amplitude<br>(mV) | KO basal | 85.40 ± 1.53 | 10 | 0.38340 |  |
|  |  | KO+FMRP | 84.63 ± 1.38 | 10 |  |  |
| **Fig. 2o**<br>Anisomycin+FMRP<sub>1-297</sub> | AP Count<br>(/1.5 s ramp) | KO basal | 8.20 ± 0.40 | 10 | **< 0.00001** |  |
|  |  | KO+FMRP | 18.70 ± 0.73 | 10 |  |  |
| **Fig. 2p**<br>Anisomycin+FMRP<sub>1-297</sub> | Rheobase (pA) | KO basal | 160.14 ± 3.18 | 10 | **< 0.00001** |  |
|  |  | KO+FMRP | 114.88 ± 3.27 | 10 |  |  |
| **Fig. 2q**<br>Anisomycin+FMRP<sub>1-297</sub> | Rheo-charge<br>(pC) | KO basal | 85.88 ± 3.36 | 10 | **< 0.00001** |  |
|  |  | KO+FMRP | 44.36 ± 2.55 | 10 |  |  |
| **Fig. 2r**<br>Anisomycin+FMRP<sub>1-297</sub> | Input resistance<br>@ depola. (MΩ) | KO basal | 96.72 ± 2.66 | 10 | **< 0.00001** |  |
|  |  | KO+FMRP | 135.52 ± 3.35 | 10 |  |  |
| **Fig. 2** \| Ca<sub>T</sub> and SK channels mediate FMRP regulation of subicular neuron excitability. |  |  |  |  |  |  |
| **Fig. 2** | **Parameter** | **Genotype** | **Mean ± SEM** | **Number of cells tested** | ***p* value<br>(WT vs KO)** |  |
| **Fig. 2b** upper panel<br>+ Z944 | AP Count<br>(/1.5 s ramp) | WT | 24.08 ± 1.44 | 8 | 0.68912 |  |
|  |  | KO | 23.24 ± 1.43 | 9 |  |  |
| **Fig. 2b** lower panel<br>+ Z944 | Δ AP Count<br>(%) | WT | 26.31% | N/A | N/A | Percentage changes in group means relative to **Fig. 1c** within genotype |
|  |  | KO | 125% | N/A |  |  |
| **Fig. 2c** upper panel<br>+ Z944 | Rheobase (pA) | WT | 91.00 ± 4.45 | 8 | 0.63232 |  |
|  |  | KO | 93.81 ± 3.72 | 9 |  |  |
| **Fig. 2c** lower panel<br>+ Z944 | Δ Rheobase<br>(%) | WT | -23.47% | N/A | N/A | Percentage changes in group means relative to **Fig. 1e** within genotype |
|  |  | KO | -39.32% | N/A |  |  |
| **Fig. 2d** upper panel<br>+ Z944 | Rheo-charge<br>(pC) | WT | 28.10 ± 2.95 | 8 | 0.66763 |  |
|  |  | KO | 29.73 ± 2.34 | 9 |  |  |
| **Fig. 2d** lower panel<br>+ Z944 | Δ Rheo-charge<br>(%) | WT | -41.58% | N/A | N/A | Percentage changes in group means relative to **Fig. 1f** within genotype |
|  |  | KO | -63.24% | N/A |  |  |
| **Fig. 2e** upper panel<br>+ Z944 | Input resistance<br>@ depola. (MΩ) | WT | 154.55 ± 8.07 | 8 | 0.13770 |  |
|  |  | KO | 139.72 ± 5.31 | 9 |  |  |
| **Fig. 2e** lower panel<br>+ Z944 | Δ Input resistance<br>@ depola. (%) | WT | 10.32% | N/A | N/A | Percentage changes in group means relative to **Fig. 1g** within genotype |
|  |  | KO | 38.07% | N/A |  |  |
| **Fig. 2f** upper panel<br>+ Z944 | Input resistance<br>@ hyperpola. (MΩ) | WT | 92.36 ± 3.30 | 8 | 0.13647 |  |
|  |  | KO | 83.94 ± 4.10 | 9 |  |  |
| **Fig. 2f** lower panel<br>+ Z944 | Δ Input resistance<br>@ hyperpola. (%) | WT | 9.51% | N/A | N/A | Percentage changes in group means relative to **Supplimentary Fig. 1a** within genotype |
|  |  | KO | 23.86% | N/A |  |  |
| **Fig. 2h** upper panel<br>+ Apamin | AP Count<br>(/1.5 s ramp) | WT | 19.51 ± 1.62 | 10 | 0.72026 |  |
|  |  | KO | 18.60 ± 1.92 | 9 |  |  |
| **Fig. 2h** lower panel<br>+ Apamin | Δ AP Count<br>(%) | WT | 2.25% | N/A | N/A | Percentage changes in group means relative to **Fig. 1c** within genotype |
|  |  | KO | 80.41% | N/A |  |  |
| **Fig. 2i** upper panel<br>+ Apamin | Rheobase (pA) | WT | 113.78 ± 6.47 | 10 | 0.57907 |  |
|  |  | KO | 119.44 ± 7.71 | 9 |  |  |
| **Fig. 2i** lower panel<br>+ Apamin | Δ Rheobase<br>(%) | WT | -4.30% | N/A | N/A | Percentage changes in group means relative to **Fig. 1e** within genotype |
|  |  | KO | -22.74% | N/A |  |  |
| **Fig. 2j** upper panel<br>+ Apamin | Rheo-charge<br>(pC) | WT | 44.50 ± 5.21 | 10 | 0.55335 |  |
|  |  | KO | 49.19 ± 5.76 | 9 |  |  |
| **Fig. 2j** lower panel<br>+ Apamin | Δ Rheo-charge<br>(%) | WT | -7.48% | N/A | N/A | Percentage changes in group means relative to **Fig. 1f** within genotype |
|  |  | KO | -39.12% | N/A |  |  |
| **Fig. 2k** upper panel<br>+ Apamin | Input resistance<br>@ depola. (MΩ) | WT | 134.83 ± 7.58 | 10 | 0.91375 |  |
|  |  | KO | 133.32 ± 11.73 | 9 |  |  |
| **Fig. 2k** lower panel<br>+ Apamin | Δ Input resistance<br>@ depola. (%) | WT | -3.76% | N/A | N/A | Percentage changes in group means relative to **Fig. 1g** within genotype |
|  |  | KO | 31.74% | N/A |  |  |
| **Fig. 2l** upper panel<br>+ Apamin | Input resistance<br>@ hyperpola. (MΩ) | WT | 81.95 ± 3.42 | 10 | 0.22977 |  |
|  |  | KO | 76.16 ± 3.09 | 9 |  |  |
| **Fig. 2l** lower panel<br>+ Apamin | Δ Input resistance<br>@ hyperpola. (%) | WT | -2.84% | N/A | N/A | Percentage changes in group means relative to **Supplimentary Fig. 1a** within genotype |
|  |  | KO | 12.37% | N/A |  |  |
| **Fig. 2n**<br>Ca<sub>T</sub> current | Ca<sub>T</sub> current<br>(pA/pF) | WT | -3.69 ± 0.59 | 9 | 0.24010 |  |
|  |  | KO | -2.75 ± 0.46 | 8 |  |  |
| **Fig. 2o**<br>SK current | SK current<br>(pA/pF) | WT | 0.59 ± 0.11 | 9 | **0.02818** |  |
|  |  | KO | 1.15 ± 0.21 | 8 |  |  |
| **Fig. 2p**<br>SK current | Normalized SK current | WT | 0.18 ± 0.03 | 9 | **0.00005** |  |
|  |  | KO | 0.41 ± 0.03 | 8 |  |  |
| **Fig. 2q**<br>SK current | SK delay (ms) | WT | 5.55 ± 0.91 | 8 | 0.29499 |  |
|  |  | KO | 4.26 ± 0.75 | 8 |  |  |
| **Fig. 2r**<br>Ca<sub>T</sub> current | Ca<sub>T</sub> current<br>(pA/pF) | WT | -2.41 ± 0.42 | 9 | 0.65425 |  |
|  |  | KO | -2.15 ± 0.41 | 8 |  |  |
| **Fig. 2s**<br>SK current | SK current<br>(pA/pF) | WT | 0.39 ± 0.07 | 9 | **0.02087** |  |
|  |  | KO | 0.92 ± 0.20 | 8 |  |  |
| **Fig. 2t**<br>SK current | Normalized SK current | WT | 0.18 ± 0.03 | 9 | **0.00018** |  |
|  |  | KO | 0.42 ± 0.04 | 8 |  |  |
| **Fig. 2u**<br>SK current | SK delay (ms) | WT | 5.23 ± 1.37 | 9 | 0.72606 |  |
|  |  | KO | 5.81 ± 0.71 | 8 |  |  |
| **Fig. 2** |  | **Genotype** | **Slope of linear regression** | **F value** | ***p* value<br>(WT vs KO)** |  |
| **Fig. 2v**<br>Linear fit |  | WT | 0.1095 | F(2,30) = 40.40436 | **0.00004** | Analysis of covariance (ANCOVA) for comparisons of linear regression |
|  |  | KO | 0.4207 |  |  |  |
| **Fig. 3 \|** Leaky RyRs drive exaggerated CICR in subicular neurons of *Fmr1* KO mice. |  |  |  |  |  |  |
| **Fig. 3** | **Parameter** | **Genotype** | **Mean ± SEM** | **Number of cells tested** | ***p* value<br>(WT vs KO)** |  |
| **Fig. 3b**<br>+ Thapsigargin | AP Count<br>(/1.5 s ramp) | WT | 28.42 ± 0.94 | 9 | 0.50664 |  |
|  |  | KO | 27.39 ± 1.23 | 7 |  |  |
| **Fig. 3c**<br>+ Thapsigargin | Rheobase (pA) | WT | 75.90 ± 2.03 | 9 | 0.57694 |  |
|  |  | KO | 73.86 ± 3.12 | 7 |  |  |
| **Fig. 3d**<br>+ Thapsigargin | Rheo-charge<br>(pC) | WT | 19.45 ± 1.00 | 9 | 0.45043 |  |
|  |  | KO | 18.16 ± 1.38 | 7 |  |  |
| **Fig. 3e**<br>+ Thapsigargin | Input resistance<br>@ depola. (MΩ) | WT | 215.91 ± 11.84 | 9 | 0.81691 |  |
|  |  | KO | 220.48 ± 15.84 | 7 |  |  |
| **Fig. 3f**<br>+ Thapsigargin | Input resistance<br>@ hyperpola. (MΩ) | WT | 104.21 ± 3.07 | 9 | **0.00061** |  |
|  |  | KO | 83.41 ± 3.63 | 7 |  |  |
| **Fig. 3h**<br>+ 20 µM ryanodine | AP Count<br>(/1.5 s ramp) | WT | 22.02 ± 1.30 | 9 | 0.73037 |  |
|  |  | KO | 21.34 ± 1.38 | 7 |  |  |
| **Fig. 3i**<br>+ 20 µM ryanodine | Rheobase (pA) | WT | 96.50 ± 4.21 | 9 | 0.31520 |  |
|  |  | KO | 103.82 ± 5.86 | 7 |  |  |
| **Fig. 3j**<br>+ 20 µM ryanodine | Rheo-charge<br>(pC) | WT | 31.65 ± 2.79 | 9 | 0.30119 |  |
|  |  | KO | 36.73 ± 4.01 | 7 |  |  |
| **Fig. 3k**<br>+ 20 µM ryanodine | Input resistance<br>@ depola. (MΩ) | WT | 161.22 ± 9.19 | 9 | 0.31618 |  |
|  |  | KO | 147.70 ± 8.78 | 7 |  |  |
| **Fig. 3l**<br>+ 20 µM ryanodine | Input resistance<br>@ hyperpola. (MΩ) | WT | 90.08 ± 3.14 | 9 | 0.08218 |  |
|  |  | KO | 79.11 ± 5.31 | 7 |  |  |
| **Fig. 3h**<br>+ 1 µM ryanodine | AP Count<br>(/1.5 s ramp) | WT | 7.97 ± 0.93 | 10 | 0.41644 |  |
|  |  | KO | 9.20 ± 1.16 | 7 |  |  |
| **Fig. 3i**<br>+ 1 µM ryanodine | Rheobase (pA) | WT | 159.68 ± 7.02 | 10 | 0.71998 |  |
|  |  | KO | 155.93 ± 7.03 | 7 |  |  |
| **Fig. 3j**<br>+ 1 µM ryanodine | Rheo-charge<br>(pC) | WT | 86.62 ± 7.66 | 10 | 0.69910 |  |
|  |  | KO | 82.18 ± 7.83 | 7 |  |  |
| **Fig. 3k**<br>+ 1 µM ryanodine | Input resistance<br>@ depola. (MΩ) | WT | 95.11 ± 3.75 | 10 | 0.88422 |  |
|  |  | KO | 95.92 ± 3.71 | 7 |  |  |
| **Fig. 3l**<br>+ 1 µM ryanodine | Input resistance<br>@ hyperpola. (MΩ) | WT | 67.71 ± 2.64 | 10 | 0.29025 |  |
|  |  | KO | 62.45 ± 4.35 | 7 |  |  |
| **Fig. 3** | **Parameter** | **Treatment** | **Mean ± SEM** | **Number of cells tested** | ***p* value<br>(WT vs KO)** | One-way ANOVA for comparison across the highlighted groups |
| **Fig. 3n** KO<br>+ S107 | AP count<br>(/1.5 s ramp) | KO basal | 7.99 ± 1.04 | 8 | **0.00003** |  |
|  |  | KO + S107 | 19.76 ± 1.38 | 8 |  | One-way ANOVA<br>F(2,19) = 0.11955<br>p = 0.88798 |
| **Fig. 3n** WT<br>+ S107 | AP Count<br>(/1.5 s ramp) | WT basal | 19.06 ± 1.22 | 7 | 0.31168 |  |
|  |  | WT + S107 | 19.93 ± 0.86 | 7 |  |  |
| **Fig. 3o** KO<br>+ S107 | Rheobase (pA) | KO basal | 165.58 ± 6.62 | 8 | **0.00002** |  |
|  |  | KO + S107 | 103.31 ± 4.85 | 8 |  | One-way ANOVA<br>F(2,19) = 0.49821<br>p = 0.65134 |
| **Fig. 3o** WT<br>+ S107 | Rheobase (pA) | WT basal | 99.50 ± 4.73 | 7 | 0.24197 |  |
|  |  | WT + S107 | 94.91 ± 3.23 | 7 |  |  |
| **Fig. 3p** KO<br>+ S107 | Rheo-charge<br>(pC) | KO basal | 92.85 ± 7.47 | 8 | **0.00004** |  |
|  |  | KO + S107 | 36.43 ± 3.28 | 8 |  | One-way ANOVA<br>F(2,19) = 0.59397<br>p = 0.56206 |
| **Fig. 3p** WT<br>+ S107 | Rheo-charge<br>(pC) | WT basal | 33.57 ± 3.08 | 7 | 0.21554 |  |
|  |  | WT + S107 | 30.46 ± 1.96 | 7 |  |  |
| **Fig. 3q** KO<br>+ S107 | Input resistance<br>@ depola. (MΩ) | KO basal | 95.46 ± 3.53 | 8 | **0.00088** |  |
|  |  | KO + S107 | 161.21 ± 12.57 | 8 |  | One-way ANOVA<br>F(2,19) = 0.21001<br>p = 0.81243 |
| **Fig. 3q** WT<br>+ S107 | Input resistance<br>@ depola. (MΩ) | WT basal | 155.97 ± 10.57 | 7 | 0.50815 |  |
|  |  | WT + S107 | 165.12 ± 10.82 | 7 |  |  |
| **Fig. 3r** KO<br>+ S107 | Input resistance<br>@ hyperpola. (MΩ) | KO basal | 66.14 ± 1.74 | 8 | **0.00248** |  |
|  |  | KO + S107 | 77.69 ± 2.08 | 8 |  | One-way ANOVA<br>F(2,19) = 0.02233<br>p = 0.97794 |
| **Fig. 3r** WT<br>+ S107 | Input resistance<br>@ hyperpola. (MΩ) | WT basal | 76.66 ± 4.22 | 7 | 0.96914 |  |
|  |  | WT + S107 | 76.72 ± 4.16 | 7 |  |  |
| **Fig. 4** \| RyR stabilization restores temporal summation and coincidence detection in *Fmr1* KO mice. |  |  |  |  |  |  |
| **Fig. 4b** | **Inter-EPSC interval (ms)** | **Genotype** | **Mean ± SEM** | **Number of cells tested** | ***p* value<br>(WT vs KO)** |  |
| **Fig. 4b**<br>Upper panel<br>Excitatory potential summation | -16 | WT | 1.66 ± 0.07 | 10 | **0.02306** |  |
|  |  | KO | 1.45 ± 0.02 | 9 |  |  |
|  | -8 | WT | 1.95 ± 0.04 | 10 | **0.01165** |  |
|  |  | KO | 1.82 ± 0.02 | 9 |  |  |
|  | -4 | WT | 2.04 ± 0.03 | 10 | 0.77018 |  |
|  |  | KO | 2.06 ± 0.07 | 9 |  |  |
|  | -2 | WT | 2.10 ± 0.02 | 10 | 0.91324 |  |
|  |  | KO | 2.10 ± 0.05 | 9 |  |  |
|  | 0 | WT | 2.11 ± 0.03 | 10 | 0.99217 |  |
|  |  | KO | 2.11 ± 0.04 | 9 |  |  |
|  | 2 | WT | 2.11 ± 0.02 | 10 | 0.68347 |  |
|  |  | KO | 2.09 ± 0.04 | 9 |  |  |
|  | 4 | WT | 2.04 ± 0.02 | 10 | 0.47370 |  |
|  |  | KO | 2.12 ± 0.12 | 9 |  |  |
|  | 8 | WT | 1.94 ± 0.04 | 10 | **0.02379** |  |
|  |  | KO | 1.83 ± 0.02 | 9 |  |  |
|  | 16 | WT | 1.66 ± 0.07 | 10 | **0.02431** |  |
|  |  | KO | 1.45 ± 0.02 | 9 |  |  |
| **Fig. 4b**<br>Middle panel<br>Excitatory potential peak width (ms) | -16 | WT | 3.43 ± 0.14 | 10 | 0.11905 |  |
|  |  | KO | 3.14 ± 0.09 | 9 |  |  |
|  | -8 | WT | 4.34 ± 0.22 | 10 | **0.00700** |  |
|  |  | KO | 3.47 ± 0.17 | 9 |  |  |
|  | -4 | WT | 4.49 ± 0.15 | 10 | **0.00083** |  |
|  |  | KO | 3.45 ± 0.21 | 9 |  |  |
|  | -2 | WT | 4.97 ± 0.45 | 10 | **0.02817** |  |
|  |  | KO | 3.69 ± 0.26 | 9 |  |  |
|  | 0 | WT | 4.57 ± 0.17 | 10 | **0.00859** |  |
|  |  | KO | 3.45 ± 0.35 | 9 |  |  |
|  | 2 | WT | 5.12 ± 0.49 | 10 | **0.01972** |  |
|  |  | KO | 3.67 ± 0.24 | 9 |  |  |
|  | 4 | WT | 4.53 ± 0.16 | 10 | **0.00054** |  |
|  |  | KO | 3.42 ± 0.21 | 9 |  |  |
|  | 8 | WT | 4.14 ± 0.22 | 10 | **0.02250** |  |
|  |  | KO | 3.47 ± 0.15 | 9 |  |  |
|  | 16 | WT | 3.40 ± 0.14 | 10 | 0.18064 |  |
|  |  | KO | 3.15 ± 0.09 | 9 |  |  |
| **Fig. 4b**<br>Lower panel<br>Excitatory potential decay time (ms) | -16 | WT | 22.29 ± 1.24 | 10 | **0.01301** |  |
|  |  | KO | 17.58 ± 1.14 | 9 |  |  |
|  | -8 | WT | 24.91 ± 1.49 | 10 | **0.00885** |  |
|  |  | KO | 18.91 ± 1.35 | 9 |  |  |
|  | -4 | WT | 24.64 ± 1.52 | 10 | **0.01610** |  |
|  |  | KO | 19.24 ± 1.29 | 9 |  |  |
|  | -2 | WT | 25.48 ± 1.79 | 10 | **0.04310** |  |
|  |  | KO | 20.29 ± 1.52 | 9 |  |  |
|  | 0 | WT | 25.61 ± 1.93 | 10 | **0.02702** |  |
|  |  | KO | 19.84 ± 1.31 | 9 |  |  |
|  | 2 | WT | 25.46 ± 1.76 | 10 | **0.03608** |  |
|  |  | KO | 20.16 ± 1.48 | 9 |  |  |
|  | 4 | WT | 24.66 ± 1.57 | 10 | **0.01342** |  |
|  |  | KO | 19.10 ± 1.21 | 9 |  |  |
|  | 8 | WT | 24.86 ± 1.49 | 10 | **0.00888** |  |
|  |  | KO | 18.92 ± 1.32 | 9 |  |  |
|  | 16 | WT | 22.25 ± 1.17 | 10 | **0.01065** |  |
|  |  | KO | 17.61 ± 1.11 | 9 |  |  |
| **Fig. 4** | **Gaussian parameter** | **Genotype** | **Parameter value** | **F value** | ***p* value<br>(WT vs KO)** |  |
| **Fig. 4e Gaussian fit** | Center of fit<br>(ms) | WT | -0.00201 | F(1,10) = 0.017909 | 0.89620 | Extra sum-of-squares F-test for comparisons of Gaussian fits |
|  |  | KO | -0.05134 |  |  |  |
| **Fig. 4e Gaussian fit** | Amplitude of fit<br>(a.u.) | WT | 0.8719 | F(1,10) = 0.335196 | 0.57542 |  |
|  |  | KO | 0.9267 |  |  |  |
| **Fig. 4e Gaussian fit** | Width at half amplitude (ms) | WT | 10.24 | F(1,10) = 11.182358 | **0.00744** |  |
|  |  | KO | 5.38 |  |  |  |
| **Fig. 4** | **Parameter** | **Genotype** | **Mean ± SEM** | **Number of cells tested** | ***p* value<br>(WT vs KO)** |  |
| **Fig. 4f** | Coincidence detection (ms) | WT | 13.70 ± 0.73 | 10 | **0.00001** |  |
|  |  | KO | 6.75 ± 0.90 | 9 |  |  |
| **Fig. 4g** | **Inter-EPSC interval (ms)** | **Genotype** | **Mean ± SEM** | **Number of cells tested** | ***p* value<br>(WT vs KO)** |  |
| **Fig. 4g**<br>Upper panel<br>Excitatory potential summation<br>+ S107 | -16 | WT | 1.52 ± 0.02 | 10 | 0.36781 |  |
|  |  | KO | 1.50 ± 0.02 | 11 |  |  |
|  | -8 | WT | 1.88 ± 0.02 | 10 | 0.09119 |  |
|  |  | KO | 1.83 ± 0.02 | 11 |  |  |
|  | -4 | WT | 2.04 ± 0.02 | 10 | 0.16448 |  |
|  |  | KO | 1.99 ± 0.02 | 11 |  |  |
|  | -2 | WT | 2.05 ± 0.02 | 10 | 0.97743 |  |
|  |  | KO | 2.05 ± 0.02 | 11 |  |  |
|  | 0 | WT | 2.11 ± 0.03 | 10 | 0.37151 |  |
|  |  | KO | 2.08 ± 0.03 | 11 |  |  |
|  | 2 | WT | 2.05 ± 0.02 | 10 | 0.97491 |  |
|  |  | KO | 2.05 ± 0.02 | 11 |  |  |
|  | 4 | WT | 2.03 ± 0.02 | 10 | 0.13898 |  |
|  |  | KO | 1.99 ± 0.02 | 11 |  |  |
|  | 8 | WT | 1.87 ± 0.02 | 10 | 0.08543 |  |
|  |  | KO | 1.82 ± 0.02 | 11 |  |  |
|  | 16 | WT | 1.52 ± 0.02 | 10 | 0.32523 |  |
|  |  | KO | 1.49 ± 0.02 | 11 |  |  |
| **Fig. 4g**<br>Middle panel<br>Excitatory potential Peak width (ms)<br>+ S107 | -16 | WT | 3.47 ± 0.17 | 10 | 0.34808 |  |
|  |  | KO | 3.27 ± 0.12 | 11 |  |  |
|  | -8 | WT | 3.78 ± 0.14 | 10 | 0.29346 |  |
|  |  | KO | 3.60 ± 0.09 | 11 |  |  |
|  | -4 | WT | 3.96 ± 0.11 | 10 | 0.51326 |  |
|  |  | KO | 3.85 ± 0.12 | 11 |  |  |
|  | -2 | WT | 3.96 ± 0.09 | 10 | 0.29371 |  |
|  |  | KO | 3.85 ± 0.06 | 11 |  |  |
|  | 0 | WT | 3.90 ± 0.09 | 10 | 0.68909 |  |
|  |  | KO | 3.96 ± 0.11 | 11 |  |  |
|  | 2 | WT | 4.01 ± 0.08 | 10 | 0.11807 |  |
|  |  | KO | 3.85 ± 0.05 | 11 |  |  |
|  | 4 | WT | 4.04 ± 0.06 | 10 | 0.17182 |  |
|  |  | KO | 3.84 ± 0.12 | 11 |  |  |
|  | 8 | WT | 3.76 ± 0.12 | 10 | 0.29210 |  |
|  |  | KO | 3.60 ± 0.09 | 11 |  |  |
|  | 16 | WT | 3.46 ± 0.18 | 10 | 0.28605 |  |
|  |  | KO | 3.23 ± 0.12 | 11 |  |  |
| **Fig. 4g**<br>Lower panel<br>Excitatory potential decay time (ms)<br>+ S107 | -16 | WT | 19.57 ± 0.91 | 10 | 0.86778 |  |
|  |  | KO | 19.39 ± 0.60 | 11 |  |  |
|  | -8 | WT | 21.29 ± 0.84 | 10 | 0.76523 |  |
|  |  | KO | 21.61 ± 0.64 | 11 |  |  |
|  | -4 | WT | 21.98 ± 0.98 | 10 | 0.72070 |  |
|  |  | KO | 22.50 ± 1.07 | 11 |  |  |
|  | -2 | WT | 22.07 ± 1.13 | 10 | 0.52446 |  |
|  |  | KO | 23.10 ± 1.10 | 11 |  |  |
|  | 0 | WT | 21.51 ± 1.01 | 10 | 0.19492 |  |
|  |  | KO | 23.70 ± 1.25 | 11 |  |  |
|  | 2 | WT | 22.04 ± 1.10 | 10 | 0.50678 |  |
|  |  | KO | 23.09 ± 1.10 | 11 |  |  |
|  | 4 | WT | 22.05 ± 1.00 | 10 | 0.71719 |  |
|  |  | KO | 22.56 ± 0.95 | 11 |  |  |
|  | 8 | WT | 20.98 ± 0.67 | 10 | 0.64288 |  |
|  |  | KO | 21.42 ± 0.63 | 11 |  |  |
|  | 16 | WT | 19.52 ± 0.93 | 10 | 0.93266 |  |
|  |  | KO | 19.42 ± 0.59 | 11 |  |  |
| **Fig. 4i** | **Gaussian parameter** | **Genotype** | **Parameter value** | **F value** | ***p* value<br>(WT vs KO)** |  |
| **Fig. 4i**<br>Gaussian fit | Center of fit<br>(ms) | WT | 0.00808 | F(1,10) = 0.004970 | 0.72252 | Extra sum-of-squares F-test for comparisons of Gaussian fits |
|  |  | KO | 0.06126 |  |  |  |
| **Fig. 4i**<br>Gaussian fit | Amplitude of fit<br>(a.u.) | WT | 0.8782 | F(1,10) = 0.008021 | 0.93040 |  |
|  |  | KO | 0.8901 |  |  |  |
| **Fig. 4i**<br>Gaussian fit | Width at half amplitude (ms) | WT | 13.52 | F(1,10) = 0.133419 | 0.72252 |  |
|  |  | KO | 12.39 |  |  |  |
| **Fig. 4** | **Parameter** | **Genotype** | **mean ± SEM** | **Number of cells tested** | ***p* value<br>(WT vs KO)** |  |
| **Fig. 4j**<br>+ S107 | Coincidence detection (ms) | WT | 12.95 ± 0.74 | 10 | 0.93641 |  |
|  |  | KO | 12.87 ± 0.68 | 11 |  |  |
| **Supplementary Fig. 1** \| AP parameters and passive membrane properties of subicular neurons. |  |  |  |  |  |  |
| **Supplementary Fig. 1** | **Parameter** | **Genotype** | **Mean ± SEM** | **Number of cells tested** | ***p* value<br>(WT vs KO)** |  |
| **Supplementary Fig. 1a** | Input resistance<br>@ hyperpola. (MΩ) | WT | 84.34 ± 5.58 | 9 | **0.02944** |  |
|  |  | KO | 67.77 ± 4.31 | 10 |  |  |
| **Supplementary Fig. 1b** | AP1-AP2 interval (mV) | WT | 5.05 ± 0.36 | 9 | 0.10484 |  |
|  |  | KO | 4.21 ± 0.33 | 10 |  |  |
| **Supplementary Fig. 1c** | AP count<br>(/burst) | WT | 2.53 ± 0.30 | 9 | 0.82055 |  |
|  |  | KO | 2.62 ± 0.23 | 10 |  |  |
| **Supplementary Fig. 1d** | Rise rate<br>(mV/ms) | WT | 339.69 ± 20.31 | 9 | 0.69735 |  |
|  |  | KO | 349.96 ± 16.49 | 10 |  |  |
| **Supplementary Fig. 1e** | Rise time<br>(ms) | WT | 0.25 ± 0.01 | 9 | 0.41141 |  |
|  |  | KO | 0.24 ± 0.01 | 10 |  |  |
| **Supplementary Fig. 1f** | Fall time<br>(ms) | WT | 0.61 ± 0.03 | 9 | 0.95753 |  |
|  |  | KO | 0.61 ± 0.02 | 10 |  |  |
| **Supplementary Fig. 1g** | Duration<br>(ms) | WT | 0.73 ± 0.03 | 9 | 0.66960 |  |
|  |  | KO | 0.71 ± 0.02 | 10 |  |  |
| **Supplementary Fig. 1h** | Amplitude<br>(mV) | WT | 83.23 ± 2.79 | 9 | 0.84161 |  |
|  |  | KO | 84.00 ± 2.63 | 10 |  |  |
| **Supplementary Fig. 1i** | RMP<br>(mV) | WT | -64.00 ± 0.51 | 9 | 0.59089 |  |
|  |  | KO | -63.61 ± 0.50 | 10 |  |  |
| **Supplementary Fig. 1j** | Capacitance<br>(pF) | WT | 109.63 ± 7.00 | 19 | 0.21378 |  |
|  |  | KO | 120.68 ± 5.22 | 19 |  |  |
| **Supplementary Fig. 1l**<br>Isolated cells | AP Count<br>(/1.5 s ramp) | WT | 26.33 ± 2.14 | 10 | **0.00090** |  |
|  |  | KO | 15.81 ± 1.71 | 12 |  |  |
| **Supplementary Fig. 1m**<br>Isolated cells | Threshold<br>(mV) | WT | -45.68 ± 0.82 | 10 | 0.89755 |  |
|  |  | KO | -45.56 ± 0.43 | 12 |  |  |
| **Supplementary Fig. 1n**<br>Isolated cells | Rheobase (pA) | WT | 92.95 ± 6.78 | 10 | **0.00054** |  |
|  |  | KO | 132.44 ± 6.71 | 12 |  |  |
| **Supplementary Fig. 1o**<br>Isolated cells | Rheo-charge<br>(pC) | WT | 30.25 ± 3.81 | 10 | **0.00051** |  |
|  |  | KO | 60.18 ± 5.78 | 12 |  |  |
| **Supplementary Fig. 1p**<br>Isolated cells | Input resistance<br>@ depola. (MΩ) | WT | 175.52 ± 15.42 | 10 | **0.00127** |  |
|  |  | KO | 116.89 ± 6.34 | 12 |  |  |
| **Supplementary Fig. 1q**<br>Isolated cells | Input resistance<br>@ hyperpola. (MΩ) | WT | 94.94 ± 5.47 | 10 | **0.00573** |  |
|  |  | KO | 76.23 ± 3.13 | 12 |  |  |
| **Supplementary Fig. 1r**<br>Isolated cells | AP1-AP2 interval (mV) | WT | 4.95 ± 0.32 | 10 | 0.13891 |  |
|  |  | KO | 4.28 ± 0.29 | 12 |  |  |
| **Supplementary Fig. 1s**<br>Isolated cells | AP count<br>(/burst) | WT | 2.80 ± 0.39 | 10 | 0.88161 |  |
|  |  | KO | 2.73 ± 0.24 | 12 |  |  |
| **Supplementary Fig. 1t**<br>Isolated cells | Rise rate<br>(mV/ms) | WT | 321.26 ± 19.57 | 10 | 0.57755 |  |
|  |  | KO | 335.39 ± 15.92 | 12 |  |  |
| **Supplementary Fig. 1u**<br>Isolated cells | Rise time<br>(ms) | WT | 0.26 ± 0.01 | 10 | 0.37933 |  |
|  |  | KO | 0.25 ± 0.01 | 12 |  |  |
| **Supplementary Fig. 1v**<br>Isolated cells | Fall time<br>(ms) | WT | 0.63 ± 0.03 | 10 | 0.47283 |  |
|  |  | KO | 0.61 ± 0.02 | 12 |  |  |
| **Supplementary Fig. 1w**<br>Isolated cells | Duration<br>(ms) | WT | 0.73 ± 0.03 | 10 | 0.24627 |  |
|  |  | KO | 0.68 ± 0.02 | 12 |  |  |
| **Supplementary Fig. 1x**<br>Isolated cells | Amplitude<br>(mV) | WT | 81.47 ± 2.68 | 10 | 0.84949 |  |
|  |  | KO | 82.12 ± 2.11 | 12 |  |  |
| **Supplementary Fig. 1y**<br>Isolated cells | RMP<br>(mV) | WT | -63.67 ± 0.72 | 10 | 0.22090 |  |
|  |  | KO | -64.72 ± 0.46 | 12 |  |  |
| **Supplementary Fig. 1z**<br>Isolated cells | Capacitance<br>(pF) | WT | 99.90 ± 8.55 | 10 | 0.21787 |  |
|  |  | KO | 112.25 ± 5.29 | 12 |  |  |
| **Supplementary Fig. 2** \| Heat-inactivated FMRP<sub>1-297</sub> fails to normalize excitability defects in *Fmr1* KO neurons. |  |  |  |  |  |  |
| **Supplementary Fig. 2** | **Parameter** | **Treatment** | **Mean ± SEM** | **Number of cells tested** | ***p* value<br>(WT vs KO)** |  |
| **Supplementary Fig. 2b**<br>Inactivated FMRP<sub>1-297</sub> | AP amplitude<br>(mV) | KO basal | 87.75 ± 1.26 | 9 | 0.21448 |  |
|  |  | KO+inFMRP | 86.66 ± 1.04 | 9 |  |  |
| **Supplementary Fig. 2c**<br>Inactivated FMRP<sub>1-297</sub> | AP Count<br>(/1.5 s ramp) | KO basal | 9.02 ± 0.67 | 9 | 0.38799 |  |
|  |  | KO+inFMRP | 9.69 ± 0.79 | 9 |  |  |
| **Supplementary Fig. 2d**<br>Inactivated FMRP<sub>1-297</sub> | Rheobase (pA) | KO basal | 160.65 ± 3.66 | 9 | 0.13811 |  |
|  |  | KO+inFMRP | 154.62 ± 3.74 | 9 |  |  |
| **Supplementary Fig. 2e**<br>Inactivated FMRP<sub>1-297</sub> | Rheo-charge<br>(pC) | KO basal | 86.46 ± 3.79 | 9 | 0.12476 |  |
|  |  | KO+inFMRP | 80.16 ± 3.76 | 9 |  |  |
| **Supplementary Fig. 2f** Inactivated FMRP<sub>1-297</sub> | Input resistance<br>@ depola. (MΩ) | KO basal | 91.43 ± 2.53 | 9 | 0.31832 |  |
|  |  | KO+inFMRP | 94.62 ± 3.09 | 9 |  |  |
| **Supplementary Fig. 3** \| SK channels are the primary effectors of Ca<sub>T</sub> channel activation in modulating subicular neuron excitability. |  |  |  |  |  |  |
| **Supplementary Fig. 3** | **Parameter** | **Genotype** | **Mean ± SEM** | **Number of cells tested** | ***p* value<br>(WT vs KO)** |  |
| **Supplementary Fig. 3b** upper panel<br>Apamin + Z944 | AP Count<br>(/1.5 s ramp) | WT | 22.11 ± 1.79 | 11 | 0.67094 |  |
|  |  | KO | 20.80 ± 2.56 | 7 |  |  |
| **Supplementary Fig. 3b** lower panel<br>Apamin + Z944 | Δ AP Count<br>(%) | WT | 13.32% | N/A | N/A | Percentage changes in group means relative to **Fig. 2h** within genotype |
|  |  | KO | 11.83% | N/A |  |  |
| **Supplementary Fig. 3c** upper panel<br>Apamin + Z944 | Rheobase (pA) | WT | 104.61 ± 6.43 | 11 | 0.91283 |  |
|  |  | KO | 105.84 ± 9.51 | 7 |  |  |
| **Supplementary Fig. 3c** lower panel<br>Apamin + Z944 | Δ Rheobase<br>(%) | WT | -8.06% | N/A | N/A | Percentage changes in group means relative to **Fig. 2i** within genotype |
|  |  | KO | -11.39% | N/A |  |  |
| **Supplementary Fig. 3d** upper panel<br>Apamin + Z944 | Rheo-charge<br>(pC) | WT | 38.02 ± 4.45 | 11 | 0.87582 |  |
|  |  | KO | 39.20 ± 6.16 | 7 |  |  |
| **Supplementary Fig. 3d** lower panel<br>Apamin + Z944 | Δ Rheo-charge<br>(%) | WT | -14.55% | N/A | N/A | Percentage changes in group means relative to **Fig. 2j** within genotype |
|  |  | KO | -20.30% | N/A |  |  |
| **Supplementary Fig. 3e** upper panel<br>Apamin + Z944 | Input resistance<br>@ depola. (MΩ) | WT | 160.65 ± 11.66 | 11 | 0.98343 |  |
|  |  | KO | 161.21 ± 27.64 | 7 |  |  |
| **Supplementary Fig. 3e** lower panel<br>Apamin + Z944 | Δ Input resistance<br>@ depola. (%) | WT | 19.16% | N/A | N/A | Percentage changes in group means relative to **Fig. 2k** within genotype |
|  |  | KO | 20.91% | N/A |  |  |
| **Supplementary Fig. 3f** upper panel<br>Apamin + Z944 | Input resistance<br>@ hyperpola. (MΩ) | WT | 88.24 ± 4.27 | 11 | 0.50460 |  |
|  |  | KO | 84.08 ± 3.59 | 7 |  |  |
| **Supplementary Fig. 3f** lower panel<br>Apamin + Z944 | Δ Input resistance<br>@ hyperpola. (%) | WT | 7.68% | N/A | N/A | Percentage changes in group means relative to **Fig. 2l** within genotype |
|  |  | KO | 10.41% | N/A |  |  |
| **Supplementary Fig. 4** \| The Ca<sub>T</sub>–RyR–SK triad forms a funtional Ca<sup>2+</sup> signaling pathway. |  |  |  |  |  |  |
| **Supplementary Fig. 4** | **Parameter** | **Genotype** | **Mean ± SEM** | **Number of cells tested** | ***p* value<br>(WT vs KO)** |  |
| **Fig. 4b**<br>+ BAPTA | AP count<br>(/1.5 s ramp) | WT | 20.52 ± 1.14 | 8 | 0.19401 |  |
|  |  | KO | 22.68 ± 1.06 | 7 |  |  |
| **Fig. 4c**<br>+ BAPTA | Rheobase (pA) | WT | 117.19 ± 5.69 | 8 | 0.36882 |  |
|  |  | KO | 123.14 ± 1.98 | 7 |  |  |
| **Fig. 4d**<br>+ BAPTA | Rheo-charge<br>(pC) | WT | 46.71 ± 4.58 | 8 | 0.45801 |  |
|  |  | KO | 50.66 ± 1.64 | 7 |  |  |
| **Fig. 4e**<br>+ BAPTA | Input resistance<br>@ depola. (MΩ) | WT | 134.15 ± 8.87 | 8 | 0.45244 |  |
|  |  | KO | 126.38 ± 3.38 | 7 |  |  |
| **Fig. 4f**<br>+ BAPTA | Input resistance<br>@ hyperpola. (MΩ) | WT | 79.55 ± 5.45 | 8 | 0.38480 |  |
|  |  | KO | 86.39 ± 5.22 | 7 |  |  |
| **Fig. 4h**<br>+ EGTA | AP count<br>(/1.5 s ramp) | WT | 23.38 ± 1.20 | 9 | **0.02599** |  |
|  |  | KO | 18.87 ± 1.39 | 9 |  |  |
| **Fig. 4i**<br>+ EGTA | Rheobase (pA) | WT | 106.37 ± 3.67 | 9 | **0.03115** |  |
|  |  | KO | 117.87 ± 3.20 | 9 |  |  |
| **Fig. 4j**<br>+ EGTA | Rheo-charge<br>(pC) | WT | 38.12 ± 2.44 | 9 | **0.02916** |  |
|  |  | KO | 46.65 ± 2.59 | 9 |  |  |
| **Fig. 4k**<br>+ EGTA | Input resistance<br>@ depola. (MΩ) | WT | 145.29 ± 6.31 | 9 | **0.01667** |  |
|  |  | KO | 125.43 ± 3.92 | 9 |  |  |
| **Fig. 4l**<br>+ EGTA | Input resistance<br>@ hyperpola. (MΩ) | WT | 77.99 ± 3.11 | 9 | 0.95484 |  |
|  |  | KO | 78.23 ± 2.71 | 9 |  |  |
| **Fig. 4m**<br>+ BAPTA | Change in AP count | WT | +1.44 | Estimates were calculated by subtracting group mean values.<br>+, increasing excitability<br>−, decreasing excitability<br>When effects occurred in opposite directions, absolute values were used to calculate percentage contributions. |  |  |
|  |  | KO | +12.37 |  |  |  |
| **Fig. 4n**<br>+ EGTA | Change in AP count | WT | +4.3 |  |  |  |
|  |  | KO | +8.56 |  |  |  |
| **Fig. 4o**<br>Nano only | Ca<sup>2+</sup> domain contribution to excitability<br>(AP count) | WT | +2.86 (40%) |  |  |  |
|  |  | KO | -3.81 (31%) |  |  |  |
| **Fig. 4o**<br>Micro only |  | WT | -4.3 (60%) |  |  |  |
|  |  | KO | -8.56 (69%) |  |  |  |
| **Fig. 4o**<br>Nano & Micro |  | WT | -1.44 |  |  |  |
|  |  | KO | -12.37 |  |  |  |

